# Essential and isoform-specific functions of stand-alone SPX receptors in plants

**DOI:** 10.64898/2026.11.30.770256

**Authors:** Houming Chen, Elena Cavallini, Yue Zhang, Felix Rico-Resendiz, Sara Christina Stolze, Jinsheng Zhu, Larissa Broger, Hirofumi Nakagami, Henning Jacob Jessen, Michael Hothorn

**Affiliations:** Structural Plant Biology Laboratory, Department of Plant Sciences, University of Geneva, 1211 Geneva, Switzerland; CIBSS - Center for Integrative Biological Signalling Studies and Institute of Organic Chemistry, University of Freiburg, 79104 Freiburg i. B., Germany; Max Planck Institute for Plant Breeding Research, 50829 Cologne, Germany; Aix Marseille Univ, CEA, CNRS, BIAM, UMR7265, EBMP, Saint-Paul-lez-Durance, 13115, France

**Keywords:** Inositol pyrophosphate, signal transduction, nutrient signaling, phosphate homeostasis, molecular binders, *Arabidopsis thaliana*, *Marchantia polymorpha*

## Abstract

Inositol pyrophosphates (PP-InsPs) are central nutrient messengers in eukaryotic cells. A small family of stand-alone SPX proteins serve as PP-InsP receptors in plant phosphate (Pi) homeostasis. Mutants impaired in PP-InsP biosynthesis display severe growth phenotypes, but higher-order *spx* mutants have not been reported. Here we present a comprehensive genetic and physiological characterization of the stand-alone SPX receptors in Arabidopsis and *Marchantia polymorpha*. Higher-order Arabidopsis *spx* mutants are dwarfed, hyperaccumulate inositol hexakisphosphate and PP-InsPs, and display constitutive Pi starvation responses. These phenotypes can be suppressed by disrupting PHR1, but not by disrupting other SPX-regulated transcription factors. Targeting the single SPX receptor of Marchantia affects thallus morphology and alters a conserved cell wall gene-expression program controlled by PP-InsP biosynthetic enzymes, MpSPX and the Marchantia PHR1 ortholog. Comparative and structure-function analyses suggest partially overlapping and partially unique signaling functions for SPX1-4 in Arabidopsis. Designed protein binders enable the isoform-specific targeting of SPX receptors in planta. Taken together, our work reveals essential functions for the stand-alone inositol pyrophosphate receptors in Arabidopsis and Marchantia.

## Introduction

Phosphorus is an essential macronutrient for plants, taken up in the form of inorganic phosphate (Pi), which despite its abundance is poorly bioavailable (Raghothama, 1999). Plants respond to Pi-limitation with developmental, physiological and signaling adaptations (Paz-Ares et al., 2022). Systemic Pi signaling is controlled by an intracellular pathway that relates changes in cytosolic Pi concentrations to transcriptional, transport and metabolic responses, enabling plants to maintain sufficient Pi levels in their cells and tissues (Paz-Ares et al., 2022; Giehl and Schaaf, 2026). Plants “measure” cellular Pi levels indirectly by means of inositol pyrophosphates (PP-InsPs), conserved eukaryotic nutrient messengers whose concentrations mirror cellular Pi pools (Dong et al., 2019; Riemer et al., 2021; Chabert et al., 2023; Pullagurla et al., 2025). PP-InsPs are signaling molecules derived from *myo*-inositol, sequentially phosphorylated by different inositol phosphate kinases (Shears and Wang, 2019; Giehl and Schaaf, 2026; Saiardi et al., 2026). Briefly, the inositol polyphosphate kinases AtIPK2α and AtIPK2β generate the inositol polyphosphate InsP_5_ from InsP_4_ (Stevenson-Paulik et al., 2002; Stevenson-Paulik et al., 2005). InsP_5_ is phosphorylated further to InsP_6_ by AtIPK1 (Stevenson-Paulik et al., 2005; Lee et al., 2015; Kuo et al., 2018). AtITPK1 and AtITPK2 catalyze the formation of the PP-InsP 5-InsP_7_ from InsP_6_ (Laha et al., 2019; Whitfield et al., 2020; Riemer et al., 2021; Cridland et al., 2025). The diphosphoinositol pentakisphosphate kinases (PPIP5Ks) AtVIH1 and AtVIH2 then generate 1,5-InsP_8_ from 5-InsP_7_ (Mulugu et al., 2007; Desai et al., 2014; Laha et al., 2015; Dong et al., 2019; Zhu et al., 2019; Rana et al., 2025). 1,5-InsP_8_ is considered the active nutrient messenger in yeast, human and plant Pi homeostasis (Zhu et al., 2019; Li et al., 2020; Chabert et al., 2023; Gu et al., 2024). In line with this, *vih1 vih2* loss-of-function mutants display constitutive Pi starvation responses (Dong et al., 2019; Zhu et al., 2019). 1,5-InsP_8_ levels are tightly controlled in cells, in part by the C-terminal phosphatase domain in PPIP5Ks, the activity of which is allosterically controlled by Pi itself (Mulugu et al., 2007; Zhu et al., 2019; Dollins et al., 2020; Benjamin et al., 2022; Raia et al., 2025) . Additional inositol pyrophosphate phosphatases are involved in plant PP-InsP catabolism (Wang et al., 2022; Gaugler et al., 2022; Laurent et al., 2024; Chalak et al., 2024; Freed et al., 2024; Schneider et al., 2025). PP-InsP biosynthesis and catabolism together shape cellular PP-InsP pools in response to changing nutrient levels.

Changes in intracellular PP-InsP levels are sensed by PP-InsP receptor proteins (Giehl and Schaaf, 2026). Among them, the SPX domain has emerged as a central and specific PP-InsP receptor (Lorenzo-Orts et al., 2020). In fungi, plants and animals SPX domains fold into small helical bundles that specifically sense PP-InsPs via a conserved basic binding surface (Wild et al., 2016; Li et al., 2024). PP-InsP binding triggers conformational changes in the SPX domain (Pipercevic et al., 2023), which in turn enables the receptor to control the activity of enzyme and membrane transporter function in *cis* (Hothorn et al., 2009; Wild et al., 2016; Luan et al., 2022; Guan et al., 2023; Yan et al., 2024; Fang et al., 2025; Yang et al., 2026), or the interaction with different target proteins in *trans* (Wild et al., 2016; Dong et al., 2019; He et al., 2021; Ried et al., 2021; Chabert et al., 2023; Park et al., 2023). In *trans* interactions are mediated by stand-alone SPX receptor proteins, of which there are four in *Arabidopsis thaliana* and one in *Marchantia polymorpha* (Secco et al., 2012; Rico-Reséndiz et al., 2020). Among the SPX – PP-InsP-regulated proteins is PHOSPHATE STARVATION RESPONSE1 (PHR1), a transcription factor and central regulator of plant Pi homeostasis (Wykoff et al., 1999; Rubio et al., 2001; Bustos et al., 2010). PHR1 contains an N-terminal Myb DNA binding domain and a C-terminal coiled coil (CC) domain (Rubio et al., 2001; Ried et al., 2021; Guan et al., 2022). AtPHR1 and OsPHR2 were initially characterized as SPX interacting proteins (Lv et al., 2014; Puga et al., 2014; Wang et al., 2014). PP-InsPs stimulate the formation of PHR – SPX complexes in vitro (Wild et al., 2016; Qi et al., 2017; Dong et al., 2019; Ried et al., 2021; Zhou et al., 2021; Guan et al., 2022) and in planta (Dong et al., 2019). Isolated AtPHR1/OsPHR2 behave as tetramers and dimers in solution, respectively (Rubio et al., 2001; Ried et al., 2021; Zhou et al., 2021; Guan et al., 2022). The PP-InsP-bound SPX receptor captures the transcription factor in a monomeric state unable to bind to target promoters, by specifically interacting with the Myb and CC domains (Ried et al., 2021; Zhou et al., 2021; Guan et al., 2022). A conserved Pi homeostasis signaling pathway has emerged from these studies: In Pi-sufficient growth conditions, the nutrient messenger 1,5-InsP_8_ accumulates, binds to stand-alone SPX receptors and triggers the formation of repressive SPX – PP-InsP – PHR complexes, limiting the PHR-mediated expression of Pi starvation induced (PSI) genes. In Pi starvation conditions, 1,5-InsP_8_ levels are reduced, SPX – PHR complexes dissociate, leading to the oligomerisation of PHRs and high-affinity promoter binding (Dong et al., 2019; Zhu et al., 2019; Ried et al., 2021). In line with this, PSI gene expression is constitutively activated in *vih1 vih2* mutants having strongly reduced 1,5-InsP_8_ levels, and in transgenic lines expressing a SPX-insensitive version of PHR1 (Dong et al., 2019; Zhu et al., 2019; Ried et al., 2021).

PHR1 additionally regulates Pi-starvation induced anthocyanin accumulation (Rubio et al., 2001; Liu et al., 2022; Li et al., 2023), which may protect Pi-starved plants from photo-oxidative stress (Hernández and Munné-Bosch, 2015). In addition to PHR1, the tandem MYB transcription factor PRODUCTION OF ANTHOCYANIN PIGMENT 1 (PAP1) controls anthocyanin biosynthetic gene expression (Borevitz et al., 2000; Teng et al., 2005). He et al. reported the InsP_6_-dependent interaction between PAP1 and SPX4 in Arabidopsis (He et al., 2021). A third transcription factor putatively involved in Pi starvation responses and anthocyanin accumulation is the brassinosteroid transcription factor BRASSINAZOLE RESISTANT1 (BZR1) (Wang et al., 2002; Singh et al., 2014; Lee et al., 2024), for which a PP-InsP-independent, constitutive interaction with SPX1 and SPX2 has been characterized in rice (He et al., 2024).

While previous studies have uncovered several important regulatory functions for stand-alone SPX receptors, known loss-of-function mutants in Arabidopsis have surprisingly mild growth phenotypes: Single *spx1*, *spx2* and *spx4* loss-of-function mutants in Arabidopsis had no apparent phenotypes, while *SPX3* RNAi lines and *spx1 spx2* double mutants displayed elevated Pi levels and PSI marker gene expression (Duan et al., 2008; Puga et al., 2014). Deletion of *SPX4* resulted in increased shoot Pi levels, anthocyanin accumulation and altered PSI gene expression (Osorio et al., 2019; He et al., 2021). Transcriptional β-glucuronidase reporter lines suggested SPX1-3 to represent broadly expressed, Pi-starvation inducible PP-InsP receptors, while SPX4 was more narrowly expressed (Duan et al., 2008). Translational reporter lines for SPX1 and SPX3 revealed low receptor levels in the roots of seedlings grown in Pi-sufficient conditions, while receptor levels strongly increased in response to Pi-starvation (Zhu et al., 2019). SPX1 and SPX3 expression and protein levels were also strongly increased in *vih1 vih2* mutants (Zhu et al., 2019). In contrast, Pi-starvation did not induce expression of SPX4 (Osorio et al., 2019). Together, these experiments suggested that SPX1-3 may operate independently from SPX4 in Arabidopsis (Puga et al., 2014; Osorio et al., 2019).

We have previously reported severe growth and developmental defects in plants with reduced 1,5-InsP_8_ levels (Zhu et al., 2019; Laurent et al., 2024). Likewise, expression of a SPX-insensitive version of PHR1 in the *phr1* mutants resulted in Pi hyper-accumulation, constitutive PSI gene expression and growth retardation (Ried et al., 2021). Given that stand-alone SPX domains are central components of the VIH1/2 – 1,5-InsP_8_ – PHR1 signaling pathway, this motivated us to examine their physiological and mechanistic functions in Arabidopsis and in *Marchantia polymorpha* (Rico-Reséndiz et al., 2020; Pullagurla et al., 2025).

## Results

### Higher-order *spx* mutants display severe growth phenotypes

We combined the previously characterized *spx1-1 spx2-1* double mutant (Puga et al., 2014) with CRISPR/Cas9 gene editing to generate single, double, triple and quadruple *spx* mutants for the four stand-alone SPX receptors in Arabidopsis (Secco et al., 2012) (Figure 1A; Supplemental Figures 1A and 1B). With the exception of *spx2-1 spx4-cr1* (*spx24* hereafter), all single and double mutant combinations were phenotypically indistinguishable from the wild type (Figure 1A; Supplemental Figures 1B-1D). The *spx24* mutant was stunted and had elevated Pi levels (Figures 1A; Supplemental Figures 1B and 1C). The *spx134* triple mutant resembled the wild type, whereas *spx234* mutants phenocopied *spx24* plants (Figure 1A; Supplemental Figure 1B-1D). When grown in soil, the *spx123* triple mutant had smaller rosettes than the wild type, accumulated more Pi and anthocyanin at seedling and adult stages, and had shorter siliques containing aborted seeds (Figures 1A-F; Supplemental Figures 1B-D). Our *spx124* mutant was not viable in soil (Figure 1A; Supplemental Figure 1B). When grown on plates, *spx124* seedlings displayed short roots and small shoots independent of the Pi content of the medium, hyperaccumulated Pi and showed constitutive anthocyanin accumulation (Figures 1D-F).

**Figure 1.**
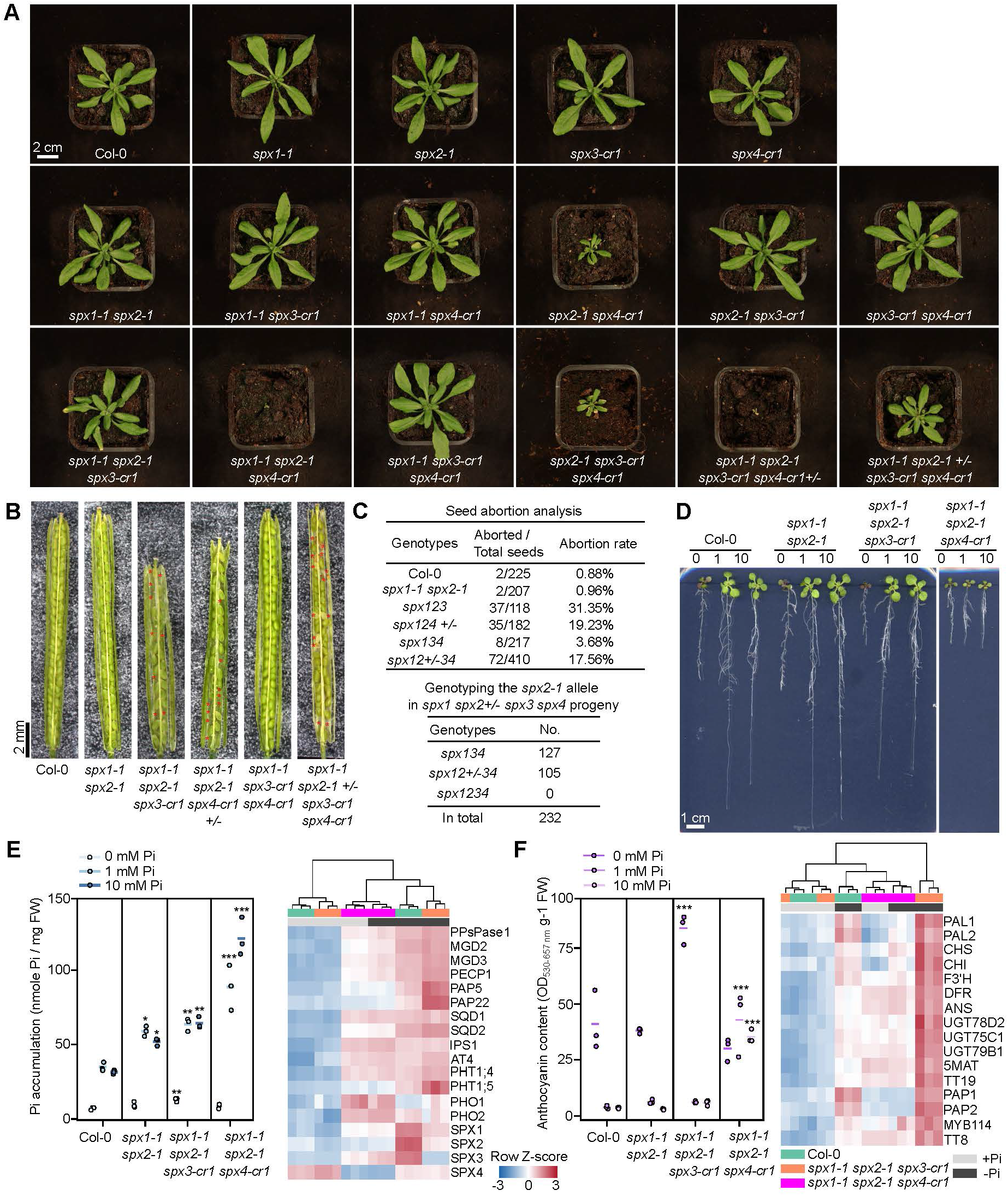
Stand-alone SPX receptors have essential functions in Arabidopsis. **(A)** Representative 4-week-old Col-0 wild type and *spx* mutant plants grown in soil. CRISPR/Cas9 mutants are indicated by -cr. Heterozygous loci are indicated by +/−. Scale bar, 2 cm. **(B)** Aborted seed phenotypes of representative Col-0 and *spx* mutant plants. Shown are opened siliques, with red asterisks marking aborted seeds. Scale bar, 2 mm. **(C)** Quantification of the seed abortion phenotypes shown in (B) (upper panel) and a segregation analysis of the *spx2-1* allele among 232 progeny of plants homozygous for *spx1-1*, *spx3-cr1* and *spx4-cr1* and heterozygous for *spx2-1* (lower panel). Seed abortion rates were calculated as the number of aborted seeds divided by the total number of seeds examined. **(D)** Representative wild type and *spx* seedlings grown in the presence of either 0, 1 or 10 mM Pi. Seedlings were precultured for 8 days and subjected to the indicated Pi treatments for additional 6 days. Scale bar, 1 cm. **(E)** Total Pi content of seedlings grown under the conditions described in (D) (left). Individual dots represent independent biological replicates (n=3), and horizontal bars indicate group means. Statistical significance was determined using a two-sided Dunnett’s multiple-comparison test, comparing each genotype with the wild-type control (Col-0) within the same treatment. P-values were adjusted using the single-step method (\**p* < 0.05, \*\**p* < 0.01, \*\*\**p* < 0.001). Heatmap of 18 Pi starvation responsive genes (right). Each column represents one biological sample in the RNA-seq experiment (n=3 per genotype). Colors indicate row Z-scores of variance-stabilized counts (blue, low; red, high). Samples were independently clustered by Euclidean distance and complete linkage. **(F)** Anthocyanin content of seedlings grown under the conditions described in (D) (left) and a heatmap of 16 anthocyanin-related genes (right), data representation as in (E).

We attempted to generate a *spx1234* quadruple mutant starting from different mutant combinations. We isolated *spx1234+/-* mutants heterozygous for *SPX4*, which again were not viable on soil (Figure 1A; Supplemental Figure 1B). A second quadruple mutant heterozygous for the *SPX2* locus (*spx12*+/-*34*) was viable, had elevated Pi levels and aborted seeds (Figures 1B and C, Supplemental Figures 1B-D). These phenotypes indicate that *SPX4* but not *SPX2* is haploinsufficient when disrupted in the respective triple receptor mutant background. A segregation analysis of different mutant combinations revealed that *spx* quadruple mutants are embryo lethal (Figure 1C). Taken together, our genetic analysis suggests partially overlapping and partially unique roles for the different SPX isoforms in Arabidopsis, and an essential function for this PP-InsP receptor family in plant growth and development.

Based on these findings, we focused our subsequent analysis on the viable *spx123* and *spx124* mutants. Comparing the total Pi content of 2-week-old seedlings, we found that *spx124* mutants accumulated Pi to an even larger extent when compared to the *spx123* or *spx12* mutants (Figure 1E). These observations are in good agreement with our transcriptomic analysis of the different mutants: PSI marker genes responded similarly in Col-0 wild type and *spx123* mutant seedlings grown in Pi-sufficient conditions (Figure 1E; Supplemental Table 1). Marker gene expression was more strongly induced in *spx123* seedlings experiencing Pi starvation, when compared to the wild type control (Figure 1E). In contrast, PSI marker genes were already induced in Pi-sufficient conditions in the *spx124* mutant, and PSI gene expression was not further induced under Pi starvation (Figure 1E). Anthocyanin accumulation was more pronounced in the *spx123* mutant experiencing Pi starvation, when compared to the wild type control (Figure 1F). Consistently, anthocyanin marker genes were more strongly induced in *spx123* mutant compared to wild type seedlings (Figure 1F; Supplemental Table 1). However, anthocyanin markers were constitutively expressed in the *spx124* mutant independent of Pi supply, in agreement with the constitutive accumulation of these pigments in *spx124* seedlings (Figures 1D and F). Together, these experiments suggest that SPX3 and SPX4 are partially redundant with SPX1 and SPX2, yet may have unique roles in regulating Pi starvation responses.

### Functional analysis of the stand-alone SPX receptor in Marchantia

We next characterized the single stand-alone SPX receptor MpSPX in *Marchantia polymorpha* (Rico-Reséndiz et al., 2020; Pullagurla et al., 2025). We attempted to generate Mp*spx^ge^* knock-out mutants using CRISPR/Cas9 gene editing (Supplemental Figure 2A). Using three different guide RNAs, we recovered many mutant alleles, which however all resulted in either in-frame insertions or in-frame deletions in a MpSPX-specific unstructured loop connecting the N-terminal α-helical hairpin motif with the helical bundle core of the SPX domain (Figures 2A and B). We speculate that these loop insertions or deletions result in a functional MpSPX receptor and that true loss-of-function mutants are not viable in our conditions, and therefore were not recovered. We thus generated *MpSPX* over-expression and RNA interference-mediated (amiRNA) lines (Figure 2C, Supplemental Figure 2B). Overexpression of MpSPX results in a reduced thallus size, which negatively correlated with MpSPX transcript and protein levels (Figures 2C and D, Supplemental Figure 2B). The amiRNA-MpSPX lines displayed a vertical thallus growth phenotype, as previously observed for loss-of-function alleles of the PPIP5K MpVip1 and the PP-InsP catabolic enzyme MpPFA-DSP1 (Figure 2C) (Laurent et al., 2024). MpSPX over-expression lines had reduced Pi levels, while amiRNA-MpSPX plants behaved similarly to the Tak-1 wild type (Figure 2E) and to the previously reported Mp*vip1^ge^* mutant (Laurent et al., 2024).

**Figure 2.**
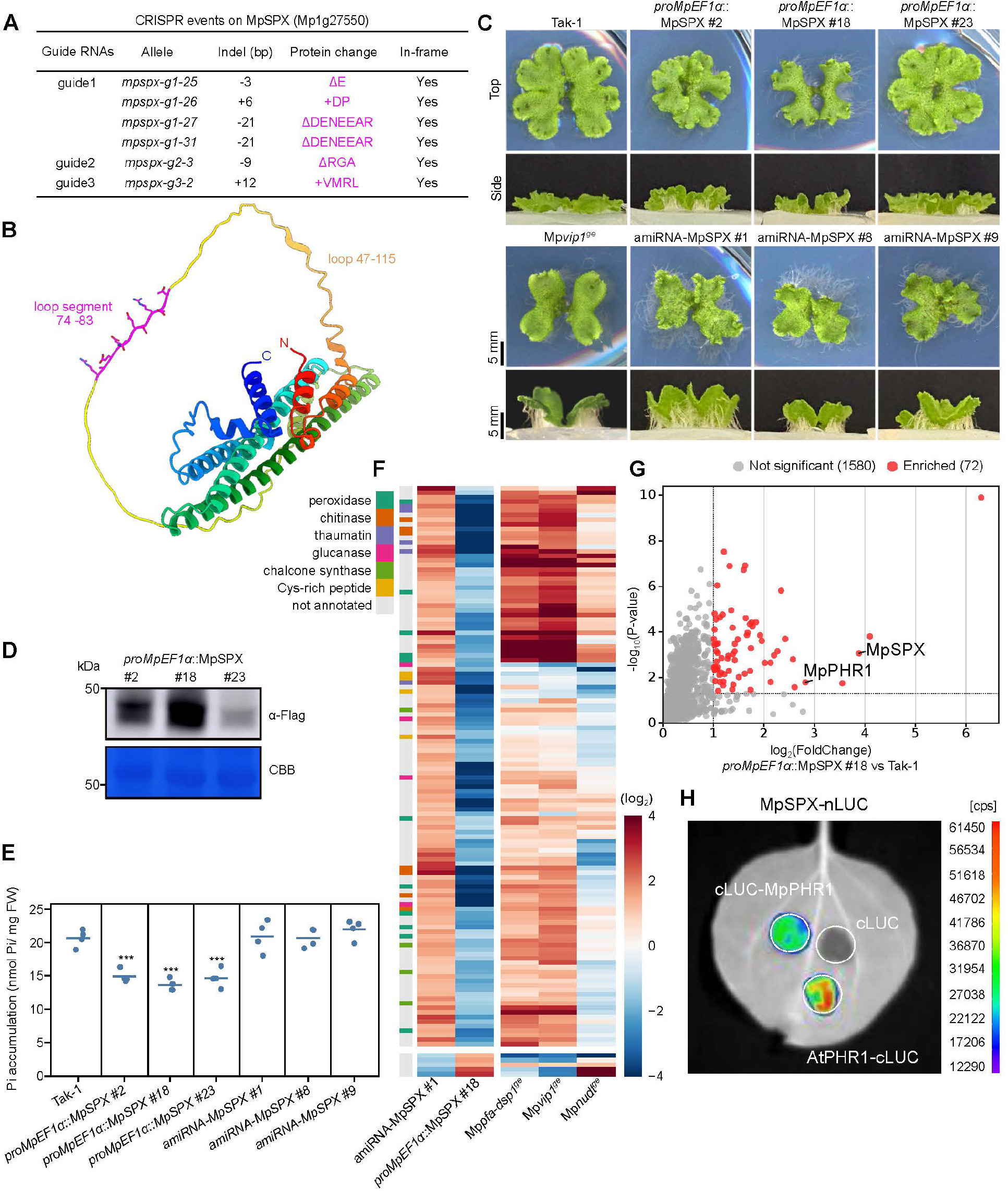
Genetic and molecular characterization of MpSPX. **(A)** CRISPR/Cas9-induced MpSPX alleles and predicted protein changes. Shown is a table summary of the characterized CRISPR/Cas9 gene editing events in a MpSPX-specific loop (highlighted in magenta). All listed alleles preserve the reading frame. Δ, deletion; +, insertion. **(B)** Ribbon diagram of a MpSPX AlphaFold3 model (pTM= 0.64) colored from N- to C-terminus from red to blue. The loop region affected by the insertions and deletions is highlighted in magenta (in bonds representation). **(C)** Top and side views of 2-week-old Tak-1, *proMpEF1α*::MpSPX, Mp*vip1^ge^* (Laurent et al., 2024) and amiRNA-MpSPX plants. Scale bars, 5 mm. **(D)** Western blot detection of FLAG-tagged MpSPX. Coomassie Brilliant Blue (CBB) staining serves as loading control. **(E)** Total Pi content of wild-type Tak-1, *MpSPX* over-expression (*proMpEF1α::*MpSPX-3xFLAG), and amiRNA-MpSPX plants. Three independent transgenic lines were analyzed for each construct. Each point represents one independent biological replicate (n=4 per group), horizontal lines indicate group means. Statistical significance was determined using a two-sided Dunnett’s multiple-comparison test, comparing each genotype with the wild-type control (Tak-1) within the same treatment (\**p* < 0.05, \*\**p* < 0.01, \*\*\**p* < 0.001). **(F)** Heatmap of 129 genes regulated in opposite directions in amiRNA-MpSPX and *proMpEF1α*::MpSPX lines (left) and in the previously reported inositol pyrophosphate biosynthesis mutants (Laurent et al., 2024) (right). Genes were selected as significantly changed in both amiRNA-MpSPX and *proMpEF1α*::MpSPX to Tak-1, in opposite directions (DESeq2, padj<0.05, |log_2_FC| >1), and expressed in both datasets (≥10 reads in ≥3 samples). The upper block contains genes induced in amiRNA-MpSPX and repressed in *proMpEF1α*::MpSPX (n=124). The lower block contains genes repressed in amiRNA-MpSPX and induced in *proMpEF1α*::MpSPX (n=5). Colors show the mean log_2_-transformed normalized expression of three biological replicates relative to the mean of the Tak-1 wild type of the same experiment. Values are capped at ±4. Genes were hierarchically clustered within each block (Euclidean distance), and the bar on the left shows the gene family. **(G)** Volcano plot of AP-MS analysis comparing FLAG-tagged *proMpEF1α*::MpSPX with the Tak-1 control. Each dot represents one protein group (3,538 groups in total). Red dots represent significantly enriched (72) protein groups defined by a log_2_ fold change ≥1 and *p*<0.05. Grey dots represent protein groups not meeting both thresholds (1,580 with a log_2_ fold change >0). P-values were calculated using two-sided, unpaired Student’s t-tests (four replicates per group). MpSPX and MpPHR1 are highlighted. **(H)** *Nicotiana benthamiana s*plit-luciferase assays of MpSPX-nLUC vs. c-LUC-MpPHR1 or AtPHR1-cLUC. Isolated cLUC was used as control. The luminescence signal is color-coded as counts per second (cps).

Based on the known functions of stand-alone SPX receptors as transcriptional repressors (Puga et al., 2014; Wang et al., 2014; Ried et al., 2021), we next compared the transcriptomes of *MpSPX* over-expression and amiRNA lines (Supplemental Figure 2D). Out of a total of 737 differentially expressed genes, 132 were significantly down-regulated in the *MpSPX* over-expression line and up-regulated in the amiRNA-MpSPX plants (Supplemental Figure 2E; Supplemental Table 2). Importantly, a large fraction of the MpSPX-regulated genes were also up-regulated in the Mp*vip1^ge^* and Mp*pfa-dsp1^ge^* mutants (Figure 2F), which contain altered PP-InsP levels (Laurent et al., 2024; Pullagurla et al., 2025). Many of the genes specifically induced in amiRNA-MpSPX plants and repressed in the *MpSPX* overexpression line are cell wall-related biosynthetic and signaling genes (Figure 2F). These findings are consistent with our previously identified function for PP-InsPs in Marchantia cell wall physiology (Laurent et al., 2024).

To further characterize the signaling mechanism of MpSPX, we performed affinity purification followed by mass spectrometry (AP-MS) using the Flag-tagged MpSPX overexpression line (Figure 2G). This identified 72 proteins enriched relative to the Tak-1 control (Figure 2G; Supplemental Table 3). To exclude proteins enriched only because they are more highly expressed in the overexpression line (Supplemental Figure 2E), we retained only candidates that met three criteria: their transcripts were not significantly induced in *MpEF1α*::MpSPX relative to Tak-1, they were supported by at least two peptides, and, like MpSPX, they were predicted to localize to the cytoplasm or nucleus (Supplemental Figure 2F). Twenty-one proteins met these criteria (Supplemental Tables 2 and 3). We then tested each of them with AlphaFold3 (Abramson et al., 2024) for complex formation with MpSPX. The only high-confidence prediction was a complex of 1,5-InsP_8_-bound MpSPX with Mp7g11330/MpGARP5, which encodes the Marchantia ortholog of AtPHR1 (Figure 2G; Supplemental Figure 2G) (Rico-Reséndiz et al., 2020; Pullagurla et al., 2025). Consistent with this prediction, both MpPHR1 and AtPHR1 interacted with MpSPX in split-luciferase assays (Figure 2H). Taken together, MpSPX regulates gene expression in Marchantia in a dose-dependent manner, controlling cell wall biosynthesis and signaling. Our genetic and biochemical data place MpSPX in a conserved inositol pyrophosphate-sensing module with the transcription factor partner MpPHR1 and with MpVip1 (Laurent et al., 2024).

### PP-InsPs hyperaccumulate in *spx* loss-of-function mutants

In plants, hormone signaling pathways commonly feed back on the synthesis of their own ligands. For example, DELLA repressors in the gibberellin pathway directly regulate the expression of gibberellin biosynthesis and receptor genes (Zentella et al., 2007), and the brassinosteroid-activated transcription factor BZR1 binds to and represses the promoters of brassinosteroid biosynthesis genes (He et al., 2005). Importantly, loss-of-function of the plant brassinosteroid receptor BRI1 leads to increased levels of both bioactive brassinosteroids and precursors in the biosynthetic pathway (Caregnato et al., 2026). We therefore quantified cellular PP-InsP levels in higher-order *spx* receptor mutants by capillary electrophoresis coupled to mass spectrometry (CE-ESI-MS) (Qiu et al., 2020; Qiu et al., 2023; Saiardi et al., 2026). We found wild type-like levels of the PP-InsP precursor InsP_5_ in our *spx24*, *spx123* and *spx124* mutants (Figure 3A). In contrast, levels of inositol hexakisphosphate (InsP_6_) were significantly higher in our *spx123* (∼1.5fold) and *spx124* (∼3fold) triple mutants, when compared to the Col-0 wild type (Figure 3A). The InsP_7_ isomers 1-InsP_7_ (∼20fold) and 5-InsP_7_ (∼10fold) were significantly enriched in the *spx124* mutant (Figure 3A). The active nutrient messenger 1,5-InsP_8_ strongly accumulated in both the *spx123* (∼5fold) and the *spx124* (∼20fold) mutants (Figure 3A). Taken together, genetic deletion of stand-alone SPX proteins has profound consequences on seedling PP-InsP pools, suggesting that plant PP-InsP receptors regulate the biosynthesis of their ligands.

**Figure 3.**
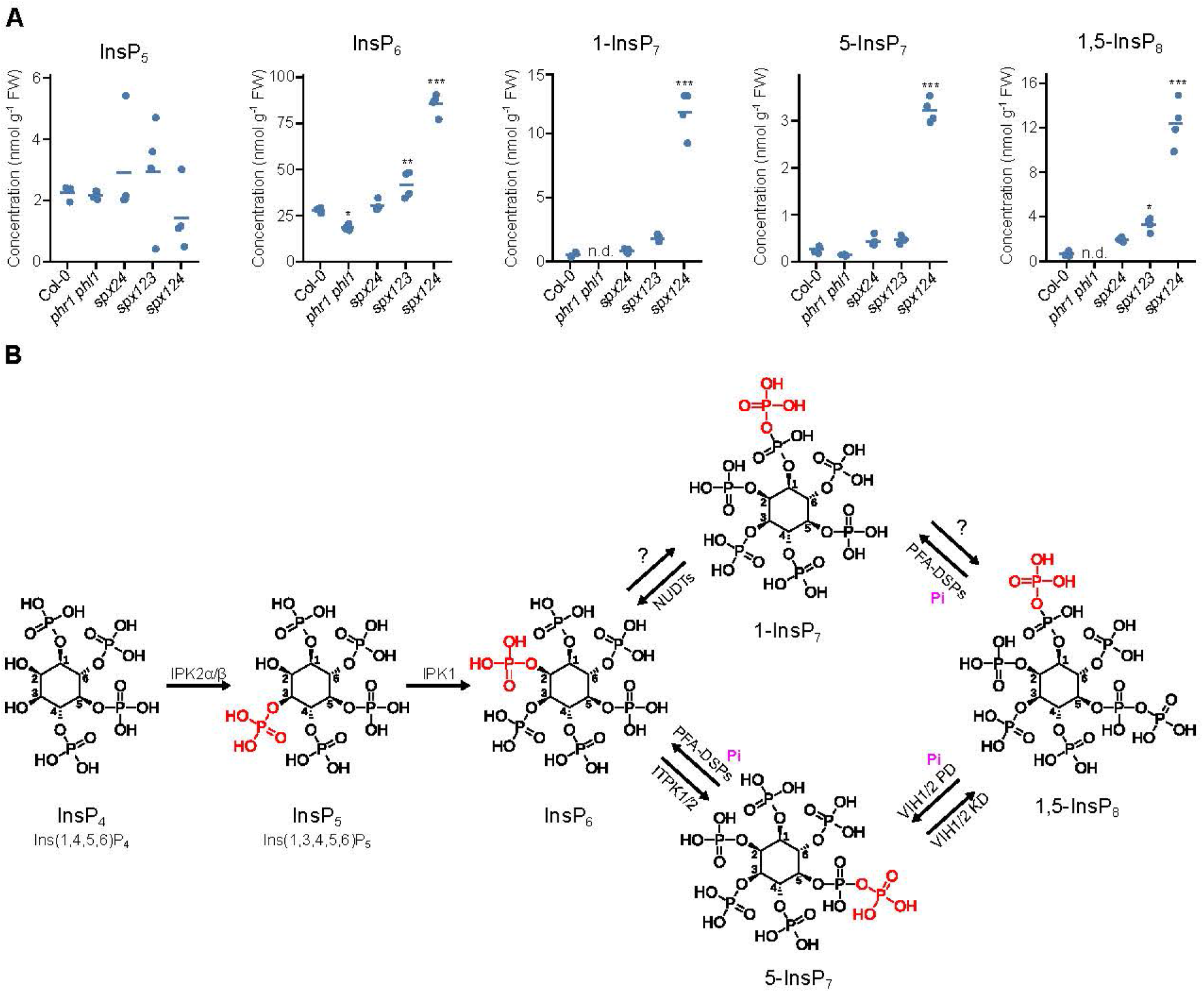
PP-InsPs hyperaccumulate in higher-order *spx* receptor mutants. **(A)** Total seedling InsP_5_, InsP_6_, 1-InsP_7_, 5-InsP_7_ and 1,5-InsP_8_ levels determined by CE-ESI-MS from 3-week-old plants grown in Pi-sufficient conditions. Values were normalized to fresh weight (FW). Dots represent individual biological replicates (n=4 per genotype), horizontal lines indicate the mean. Statistical significance was assessed by a two-sided Dunnett’s multiple-comparison test, comparing each genotype with the Col-0 wild type control ( n.d., not detected; \**p* < 0.05, \*\**p* < 0.01, \*\*\**p* < 0.001). **(B)** Schematic overview of inositol phosphate biosynthesis and breakdown in Arabidopsis, with the indicated enzymes and metabolites, adapted from (Giehl and Schaaf, 2026). Reaction steps are highlighted in red, enzyme activities inhibited by Pi are indicated in magenta.

Based on the known functions of stand-alone SPX receptors as transcriptional repressors, we next asked whether the transcript levels of PP-InsP biosynthetic and catabolic enzymes are affected in the *spx24*, *spx123* and *spx124* mutants. We analyzed the expression levels of the known PP-InsP biosynthetic enzymes IPK2α/β, IPK1, ITPK1/2 and VIH1/2 (Figure 3B) in our RNAseq experiments (Supplemental Figure 3). We found increased transcript levels for IPK1, ITPK2 and VIH1 in our *spx123* and *spx124* mutant lines (Supplemental Figure 3). However, expression of the PP-InsP catabolic enzymes PFA-DSP1/PFA-DSP2/PFA-DSP4 and NUDT13/NUDT17 was likewise increased (Supplemental Figure 3). Thus, the changes in cellular PP-InsP pools cannot simply be explained by altered expression of known PP-InsP biosynthetic enzymes (Figure 3B).

### Stand-alone SPX receptors have distinct expression patterns

Our genetic experiments in Arabidopsis suggest that the SPX receptors have partially redundant and partially distinct functions. To explore these differences, we examined the expression domains of the four SPX proteins in developing roots and cotyledons. Translational fusions of SPX1 and SPX3 were not detectable in seedlings grown under Pi-sufficient conditions, but both proteins accumulated in the root meristem, the differentiation zone and the cotyledon epidermis upon Pi starvation (Figures 4A and B), as previously reported (Zhu et al., 2019). In contrast, SPX2 was readily detected in roots and cotyledons in Pi-sufficient and Pi-deficient conditions (Figures 4A and B). SPX4 accumulated specifically in the root vasculature regardless of Pi supply and was not detected in cotyledons (Figures 4A and B). In line with these observations, Pi starvation induced the expression of *SPX1*, *SPX2* and *SPX3*, but not of *SPX4* (Figure 4C). Finally, western blotting confirmed that the SPX1-3 proteins accumulate in response to Pi starvation (Figure 4D).

**Figure 4.**
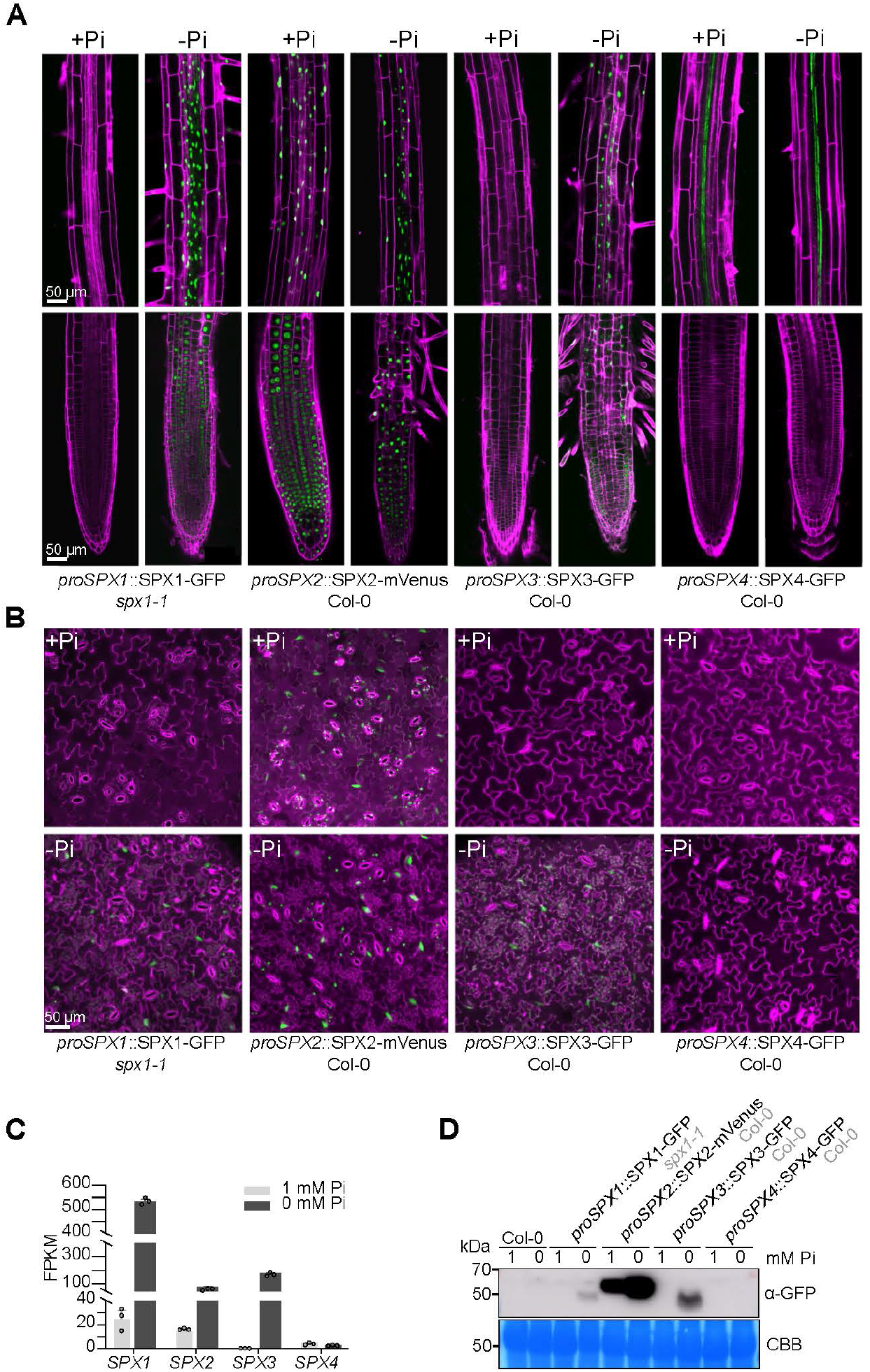
Stand-alone SPX receptor isoforms have distinct expression patterns. Confocal imaging of SPX fluorescent protein fusions in **(A)** roots and **(B)** cotyledons of 8-day-old seedlings grown for additional 4 days in Pi-sufficient (+Pi) or Pi-starvation (-Pi) conditions. Green indicates reporter fluorescence; magenta indicates the propidium iodide (PI)-stained cell outlines. Scale bars, 50 µm. **(C)** RNA-seq-derived SPX1-4 transcript abundance expressed as FPKM. Bars show mean ± SD; n=3 biological replicates for each genotype. **(D)** Anti-GFP immunoblots of the SPX reporter lines shown in (A) and (B). CBB staining serves as a loading control.

We next tested whether SPX receptors with overlapping expression patterns can complement the *spx123* mutant (Figure 1; Figures 4A and B). In soil-grown plants, *proSPX1::*SPX1-GFP, *proSPX2::*SPX2-mVenus and *proSPX3::*SPX3-GFP largely restored shoot growth and anthocyanin content towards wild-type levels (Supplemental Figure 4). However, only *proSPX2::*SPX2-mVenus rescued the Pi hyperaccumulation phenotype of *spx123* plants (Supplemental Figures 4B and 4G). Taken together, the stand-alone SPX receptors of Arabidopsis differ both in their expression patterns and in their ability to complement the *spx123* mutant.

### The SPX2 CC binding surface is essential for receptor function

Given that SPX2-mVenus expressed from its native promoter could fully rescue the growth and nutrient phenotypes of the *spx123* mutant, we next performed structure-function analyses with SPX2. Previous studies have identified three functionally important surfaces in SPX receptors, including the PP-InsP ligand binding surface (Wild et al., 2016; Zhou et al., 2021; Guan et al., 2022; Li et al., 2024), the interaction surface with the CC domain of PHR1 (Ried et al., 2021; Zhou et al., 2021; Guan et al., 2022) and the region occupied by the Myb DNA-binding domain in experimental SPX – PHR complex structures (Zhou et al., 2021; Guan et al., 2022). We mapped the corresponding regions onto an AlphaFold3 (Abramson et al., 2024) model of the AtSPX2 – AtPHR1 complex (Figure 5A) and designed point-mutations in the putative CC (CCmu, Figure 5B), PP-InsP (IP8mu, Figure 5C) and Myb domain binding (MYBmu, Figure 5D) surfaces. We expressed wild type SPX2 and the mutant variants in the *spx123* mutant (Figure 1 and Supplemental Figure 1) and performed genetic complementation assays in T3 generation. Expression of wild-type SPX2 fully rescued the growth, Pi homeostasis and anthocyanin accumulation phenotypes of *spx123* plants (Figures 5E-H). In contrast, the SPX2 CCmu version failed to rescue the growth phenotypes of *spx123*, and had significantly elevated Pi and anthocyanin levels (Figures 5E-H). Three IP8mu lines could partially rescue the *spx123* phenotype (Figures 5E-H). The MYBmu lines displayed intermediate phenotypes (Figures 5E-H). Together, our experiments confirm the CC and Myb binding surfaces to be important for the cellular functions of stand-alone SPX receptors in Arabidopsis, consistent with previous structural and biochemical studies (Ried et al., 2021; Zhou et al., 2021; Guan et al., 2022).

**Figure 5.**
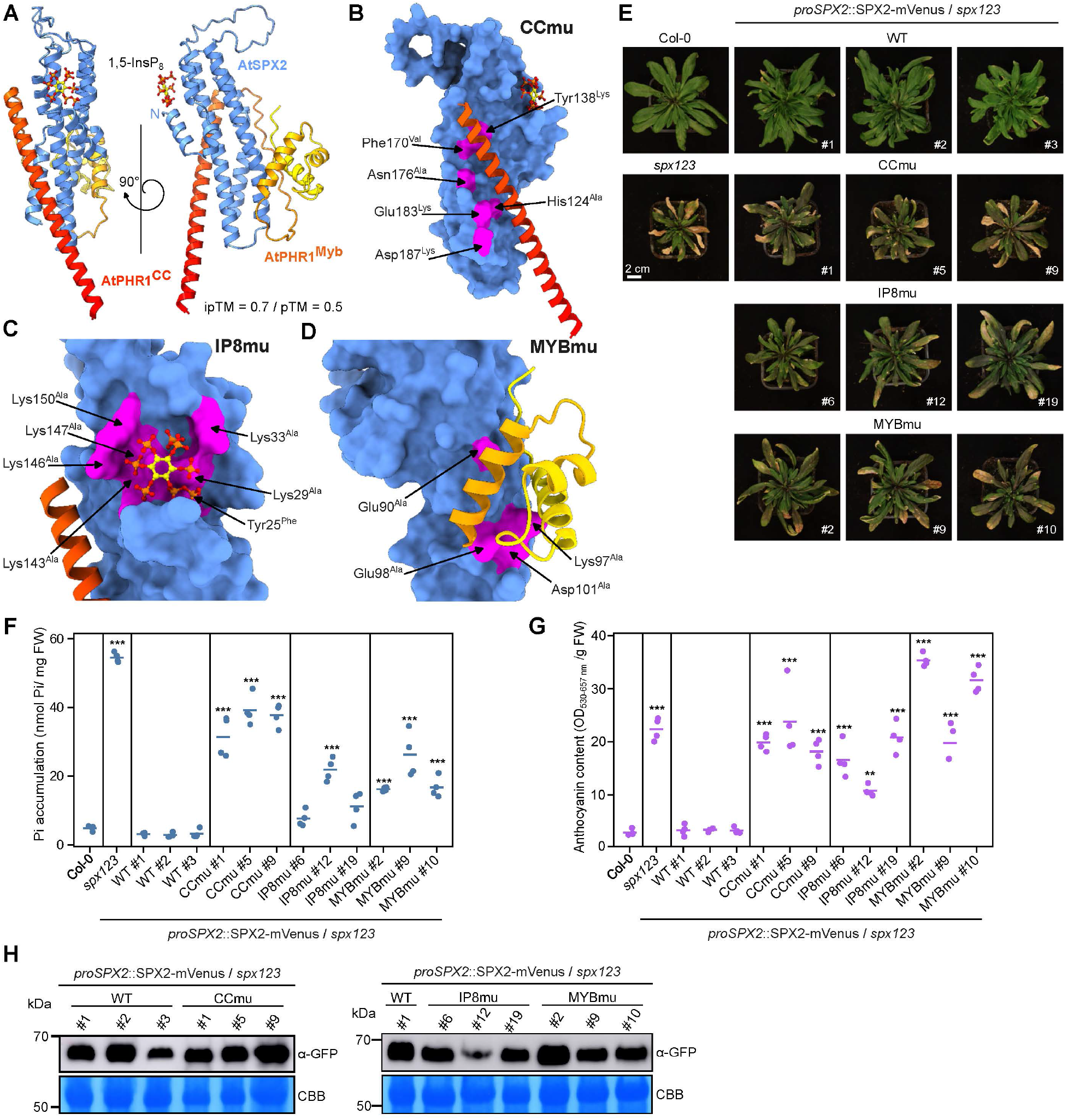
The SPX2 CC binding surface is essential for receptor function. **(A)** Complex model of the AtSPX2 – AtPHR1 complex. Shown is a ribbon diagram of the AlphaFold3 complex model in two orientations, with the SPX2 receptor in blue and the PHR1 transcription factor (residues 226-362) colored from N- to C-terminus in yellow to red. A 1,5-InsP_8_ molecule is shown in bonds representation. **(B)** Molecular surface view of SPX2 with mutations in the PHR1 coiled-coil (CCmu) indicated in magenta. **(C)** Surface view of the PP-InsP binding surface in SPX2. Mutations (IP8mu) target the conserved Lys and Tyr residues involved in 1,5-InsP_8_ coordination. **(D)** Surface view of the SPX2 – PHR1 Myb domain interface, with interface mutations (MYBmu) highlighted in magenta. **(E)** Representative rosette phenotypes of 6-week-old wild-type Col-0 and *spx123* complementation lines. Independent transgenic lines are indicated. Scale bar, 2 cm. Quantification of **(F)** Pi and (**G**) anthocyanin content in Col-0, *spx123*, and *spx123-*complementation lines. Individual dots represent independent biological replicates (n=4), horizontal lines denote group means. Statistical significance was determined using a two-sided Dunnett’s multiple-comparison test, comparing each genotype with the wild-type control (Col-0) within the same treatment. P-values were adjusted using the single-step method (\**p* < 0.05, \*\**p* < 0.01, \*\*\**p* < 0.001). **(H)** Immunoblot analysis of SPX2-mVenus and its structural variants in the indicated transgenic lines using an anti-GFP antibody. Coomassie brilliant blue (CBB) staining is shown as a protein loading control. Molecular weight markers are indicated.

### SPX1-4 and PHR1 act in a common genetic pathway

We previously showed that expressing a PHR1 variant that cannot be bound by SPX receptors causes Pi hyperaccumulation, constitutive PSI gene expression and growth retardation (Ried et al., 2021). Based on this finding, and on the failure of the SPX2 CCmu variant to complement *spx123* plants (Figure 5), we hypothesized that the severe growth phenotypes of higher-order *spx* mutants are caused, at least in part, by constitutive activation of transcription factors that would normally be repressed by SPX receptors. Besides PHR1 (Rubio et al., 2001; Puga et al., 2014; Dong et al., 2019; Zhu et al., 2019; Ried et al., 2021), the MYB transcription factor PAP1 and the brassinosteroid transcription factor BZR1 have been reported to interact with SPX proteins (He et al., 2021; He et al., 2024). We therefore disrupted *PHR1*, *PAP1* and *BZR1* in the *spx123* mutant by CRISPR/Cas9 gene editing (Supplemental Figure 5A). Loss of *PHR1*, but not of *PAP1* or *BZR1*, fully suppressed the growth phenotype of *spx123* plants (Figure 6A; Supplemental Figures 5B and C). The *phr1 spx123* quadruple mutant still had slightly elevated Pi pools and wild-type-like anthocyanin levels (Figure 6B). *pap1 spx123* plants had reduced levels of anthocyanin compared to *spx123* (Figure 6B) (Teng et al., 2005). The *bzr1 spx123* quadruple mutant was indistinguishable from the *spx123* parental line (Figures 6A and B; Supplemental Figures 5B and C). Importantly, loss of *PHR1* could fully suppress the very severe growth phenotypes of *spx1234+/-* plants (Figures 6A-C, Supplemental Figure 5C). Homozygous *phr1 spx1234* plants were viable at seedling stage on plates, but failed to grow when transferred to soil (Figures 6A-C).

**Figure 6.**
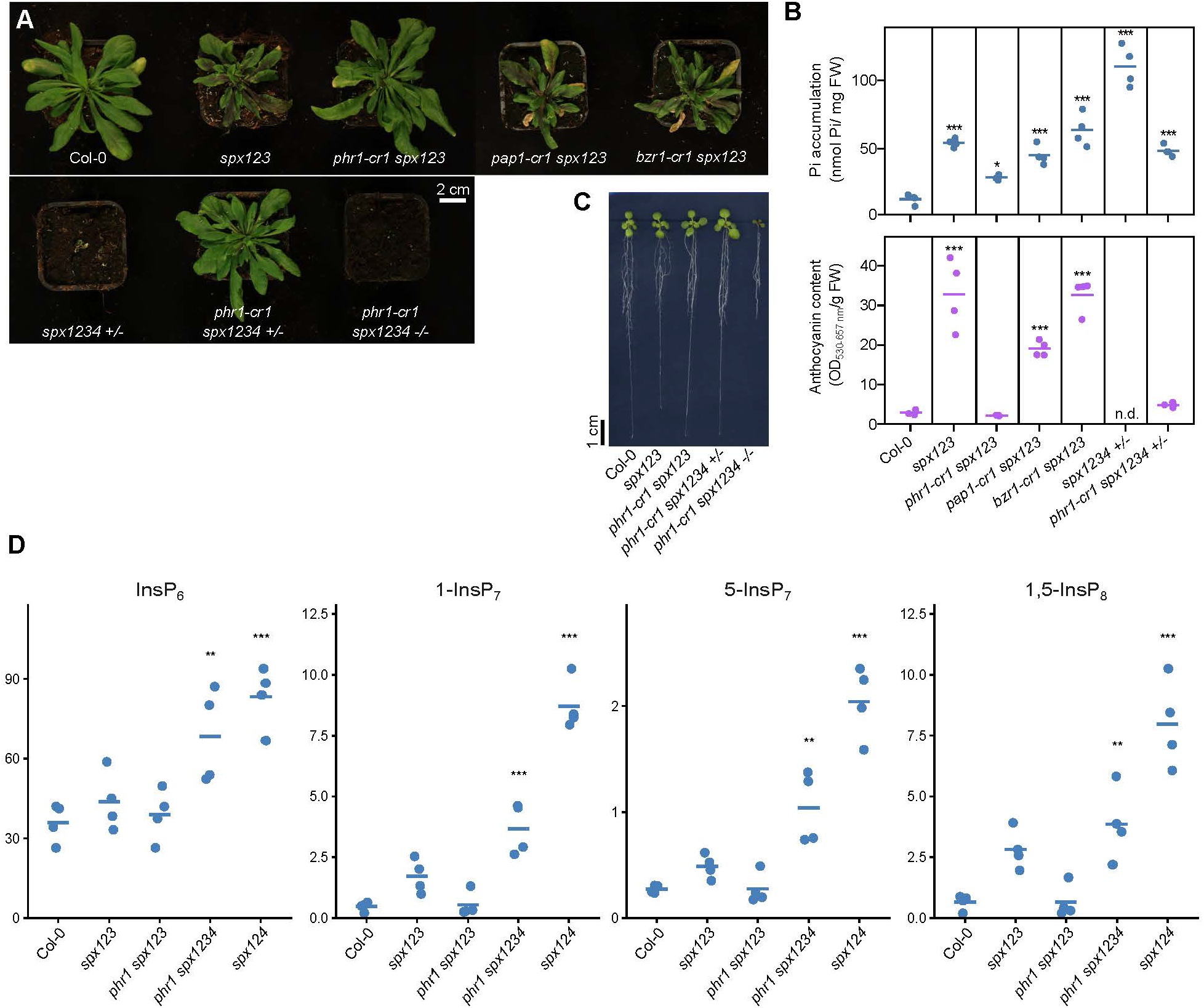
Disrupting *PHR1* suppresses the *spx* mutant growth phenotypes. **(A)** Representative images of soil-grown 6-week-old plants of *spx* mutants carrying *PHR1*, *PAP1* or *BZR1* CRISPR alleles. Scale bars, 2 cm. **(B)** (Top) Pi accumulation in the indicated genotypes, normalized to fresh weight (nmol Pi mg⁻¹ FW). (Bottom) Anthocyanin content in the indicated genotypes, expressed as OD_530–657 nm_ per g fresh weight. Individual dots represent independent biological replicates (n=4), and horizontal lines indicate the mean (n.d., not determined; \**p* < 0.05; \*\*\**p* < 0.001). **(C)** Seedling growth phenotypes of Col-0, *spx123*, *phr1-cr1 spx123*, *phr1-cr1 spx1234+/−*, and *phr1-cr1 spx1234−/−* plants. Seedlings were grown for 8 days on ^½^MS media before being transferred to the 1 mM Pi condition for an additional 6 days. Scale bar, 1 cm. **(D)** Total seedling InsP_6_, 1-InsP_7_, 5-InsP_7_ and 1,5-InsP_8_ levels determined by CE-ESI-MS from 3-week-old plants grown in Pi-sufficient conditions. Values were normalized to fresh weight (FW). Dots represent individual biological replicates (n=4 per genotype), horizontal lines indicate the mean. Statistical significance was assessed by a two-sided Dunnett’s multiple-comparison test, comparing each genotype with the Col-0 wild type control (n.d., not detected; ns, not significant; \**p* < 0.05, \*\**p* < 0.01, \*\*\**p* < 0.001).

We next characterized whether disrupting PHR1 in our higher order spx mutants has an effect on cellular PP-InsP pools. We found 1-InsP_7_, 5-InsP_7_ and 1,5-InsP_8_ levels to be lower in *phr1 spx123* plants when compared to the *spx123* mutant (Figure 6D). Likewise, InsP_6_, 1-InsP_7_, 5-InsP_7_ and 1,5-InsP_8_ levels were lower in *phr1 spx1234* mutants when compared to *spx124* plants (Figure 6D; the *spx1234* mutant is not viable, compare Figure 1). Together, these results indicate that loss of SPX-mediated repression of PHR1 is a major cause of the severe phenotypes found in higher-order *spx* mutants, providing strong genetic support for a central role of the SPX – PP-InsP – PHR1 signaling module in plant Pi homeostasis, which may already be active during early developmental stages (Supplemental Figure 5D).

### Targeting specific SPX isoforms with designed molecular binders

The functional diversification of stand-alone SPX receptors in Arabidopsis and the essential functions of MpSPX prompted us to design isoform-specific molecular binders targeting the critical CC and MYB-domain interfaces in SPX receptors. Binders against MpSPX and AtSPX2 were designed using BindCraft (Pacesa et al., 2025). A total of 100 binders per receptor passed the selection criteria (see Methods, Figure 7A and Supplemental Table 4). From the top designs we selected structurally diverse binders, and validated their interaction in transient split-luciferase assays against MpSPX and AtSPX2, respectively (Figures 7B and C). Next, we expressed strongly interacting candidates recombinantly in *E. coli* and quantified their interaction with MpSPX and AtSPX2 by grating-coupled interferometry (GCI) (Figures 7D and 7E; Supplemental Figure 6A). The top binder design bound MpSPX in the picomolar range, a rather tight interaction for a one-shot design approach (Figure 7D). The top binder for AtSPX2 bound the receptor with low nanomolar affinity in both the absence and the presence of 1 mM InsP_6_ (Figure 7D and Supplemental Figure 6B). Mutations in the AtSPX2 receptor – molecular binder interface strongly reduced binding of the mutated binder to the SPX domain (Figures 7D and E; Supplemental Figure 6D). The Marchantia binder showed no detectable binding to the Arabidopsis receptor, suggesting receptor-specific interaction (Supplemental Figure 6C).

**Figure 7.**
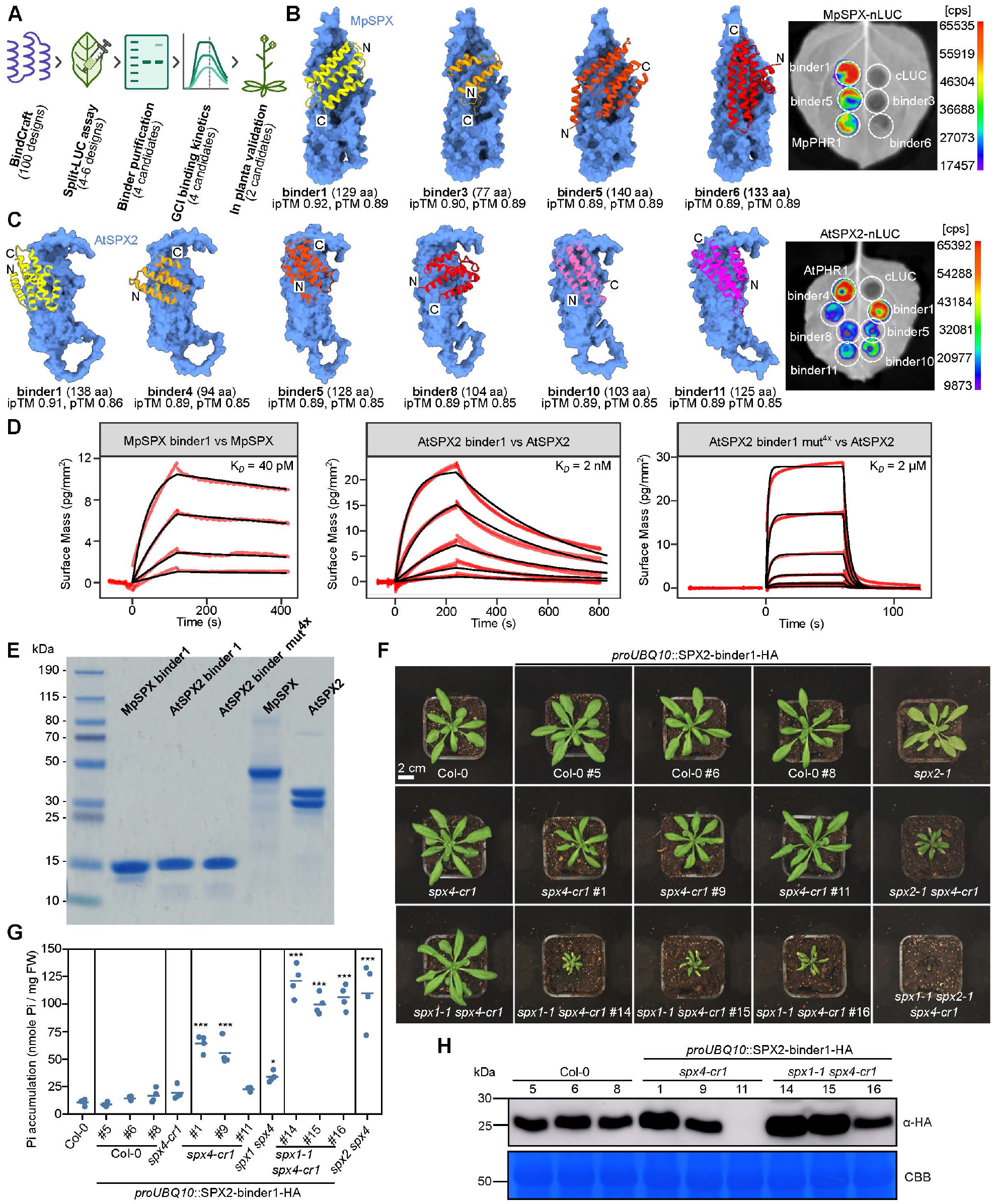
Designed protein binders target specific SPX receptor isoforms in planta. **(A)** Schematic flowchart of the computational binder design, validation and in planta expression. **(B)** Molecular binders targeting MpSPX. Shown are the ranked BindCraft complex models for selected binders with MpSPX shown as a molecular surface (in blue) and the binders as ribbon diagrams colored from yellow to red. The sizes of the respective binders and their associated AlphaFold3 interface predicted TM-scores (ipTM) are indicated below. A split-luciferase assay in *N. benthamiana* is shown alongside, with MpSPX fused to a C-terminal nLUC tag. The different binders and the MpPHR1 control carry N-terminal cLUC tags. **(C)** Molecular binder design for AtSPX2. Shown are six top hits represented as in (A), with a split-luciferase assay shown on the right. **(D)** Grating-coupled interferometry binding assays. MpSPX or AtSPX2 were immobilized on the chip surface, and the top binders were used as analyte, including an AtSPX2 binder1 mutant variant, carrying four point mutations in the binder-interaction surface (AtSPX2 binder1 mut^4x^, Y37A/R38E/Y69A/M80A). Shown are raw sensorgrams in red, and the respective fits for a 1:1 binding model in black (n=2). Dissociation constants (K*_D_*) are reported alongside. **(E)** SDS-PAGE analysis of the purified binders and SPX receptors used in (D). **(F)** Rosette phenotypes of 4-week-old Col-0, *spx4-cr1* or *spx1-1 spx4-cr1* plants expressing *proUBQ10::SPX2-binder1-HA* (T2 generation). The *spx2-1*, *spx2-1 spx4-cr1* and *spx1-1 spx2-1 spx4-cr1* mutants are shown alongside for comparison (right column). Scale bar, 2 cm. **(G)** Total Pi levels of *proUBQ10::SPX2-binder1-HA*-expressing transgenic lines. Each point represents one independent biological replicate (n=4 per group), and the horizontal lines indicate group means. Statistical significance was determined using a two-sided Dunnett’s multiple-comparison test, comparing each genotype with the wild-type control (Col-0) within the same treatment (\**p* < 0.05, \*\**p* < 0.01, \*\*\**p* < 0.001). **(H)** Anti-HA immunoblot of *proUBQ10::SPX2-binder1-HA*-expressing transgenic lines from (F). CBB staining serves as a loading control.

We could not recover transformants expressing the MpSPX binder1 under the control of the *proMpEF1α* promoter. Stable transgenic lines constitutively overexpressing the top AtSPX2 binder in Col-0 background displayed no visible growth phenotypes and had wild type-like Pi levels (Figure 7F-7H). Expression of AtSPX2 binder1 in the *spx4* or *spx14* mutant backgrounds partially recapitulated the phenotypes of *spx24* or *spx124* plants, respectively (Figures 7F and 7G; Figure 1A). The strength of the phenotype correlated with the protein expression level of the binder (Figure 7H). Taken together, our quantitative biochemical and genetic experiments suggest that isoform-specific, high affinity molecular binders for plant SPX receptors can be obtained.

## Discussion

Our genetic analysis of stand-alone SPX receptors in Arabidopsis and Marchantia suggests that these PP-InsP sensors have essential functions in plant growth and development (Figures 1 and 2), in good agreement with the severe loss-of-function phenotypes previously reported for plant PPIP5Ks, enzymes that generate the SPX ligand (Dong et al., 2019; Zhu et al., 2019). Our findings suggest that the isolated gene expression and Pi homeostasis phenotypes previously reported for Arabidopsis and rice *spx* mutants are at least in part due to the genetic and functional redundancy of stand-alone SPX receptors in flowering plants (Duan et al., 2008; Lv et al., 2014; Puga et al., 2014; Wang et al., 2014; Zhong et al., 2018; Osorio et al., 2019; He et al., 2021; Zhou et al., 2021). Deletion of PHR1 rescues the growth and molecular phenotypes of higher-order *spx* mutants (Figure 6), providing further genetic support for the central function of the VIH1/2 – SPX – PHR1 signaling module in Arabidopsis Pi homeostasis (Wild et al., 2016; Zhu et al., 2019; Ried et al., 2021; Giehl and Schaaf, 2026). Our finding that amiRNA-MpSPX lines mirror the transcriptional changes and thallus growth phenotypes of Mp*vip1^ge^* plants, and that MpSPX interacts with MpPHR1, suggests that this signaling module is fully conserved in Marchantia, where it mainly controls a cell wall-related gene expression program rather than PSI gene expression (Figure 2), in agreement with earlier reports (Laurent et al., 2024). The phenotypes of our *phr1 spx123*, *pap1 spx123* and *bzr1 spx123* mutants identify PHR1 as the main target of stand-alone SPX receptors in Arabidopsis, while the severe growth phenotypes of *spx1234* mutants suggest that other SPX-regulated proteins remain to be identified.

The strong hyperaccumulation of InsP_6_ and PP-InsPs in higher-order *spx* mutants indicates that SPX receptors exert feedback control on PP-InsP metabolism by an as yet unknown mechanism, which may operate on specific InsP_6_ and PP-InsP pools (Kim et al., 2025). We speculate that the elevated Pi levels in our *spx* mutants inhibit the phosphatase domains of PPIP5Ks and PFA-DSP enzymes (Laurent et al., 2024; Raia et al., 2025), shifting the balance towards net PP-InsP biosynthesis (regulation indicated in magenta in Figure 3B). In line with this, deletion of *PHR1* in higher order *spx* mutants reduces cellular Pi and PP-InsP levels (Figures 6B and D). The abundance of 1,5-InsP_8_ in our *spx123* and *spx124* mutants (Figure 3A) may in part rationalize the mild phenotypes of *spx* single and double mutant combinations, with the remaining receptors being tightly associated with the active nutrient messenger (Wild et al., 2016).

Our structure-function studies with SPX2 in Arabidopsis suggest that the interaction surface with the PHR1 coiled-coil domain is essential for receptor function (Figure 5). In contrast, the SPX2 IP8mu variant could partially rescue the *spx123* phenotypes (Figure 5), suggesting either that SPX domains can repress PHR1 in the absence of a PP-InsP ligand, as previously suggested for rice SPX2 (Zhou et al., 2021), or that the IP8mu protein adopts a ligand-free but active conformation. We envision a scenario in which nutrient-dependent changes in PP-InsP pools quantitatively regulate the association and dissociation of SPX – PHR1 complexes, and thereby the ability of PHR1 to bind to target promoters (Wild et al., 2016; Qi et al., 2017; Zhu et al., 2019; Ried et al., 2021; Zhou et al., 2021; Guan et al., 2022; Raia et al., 2025).

Although our higher-order *spx* mutants reveal considerable genetic redundancy within the stand-alone SPX receptor family, SPX2 and SPX4 clearly differ in their expression domains and in their regulation by Pi (Figures 1 and 4), in agreement with earlier studies (Duan et al., 2008). We characterize SPX4 as a constitutively expressed, vascular PP-InsP receptor (Figure 4). Previous studies have identified SPX4 as a regulator of shoot Pi-starvation responses, including both PHR1-dependent and -independent pathways (Osorio et al., 2019). Moreover, recent cell-type-specific translatome analyses have highlighted the importance of phloem companion cells in coordinating systemic responses to Pi deprivation (Xia et al., 2025). Although the precise identity and physiological significance of SPX4-expressing vascular cells remain to be established, these observations raise the possibility that spatially restricted SPX activity contributes to tissue-specific regulation of nutrient signaling. Together, our findings suggest that differences in protein distribution and Pi responsiveness may contribute to the functional specialization of SPX family members.

To dissect these receptor-specific functions, we designed and characterized de novo binders targeting the functionally important interaction surfaces in MpSPX and AtSPX2. One-shot design with BindCraft (Pacesa et al., 2025) yielded binders that engage their targets with nano- to picomolar affinity and discriminate between SPX paralogs (Figure 7). Expressing the top AtSPX2 binder in wild-type, *spx4* and *spx14* plants phenocopied the loss of *SPX2*, indicating that the binder acts on SPX2 specifically in planta (Figure 7). Our pipeline combines the rapid screening of binder candidates in transient split-luciferase assays with quantitative in vitro and in planta validation (Figure 7A), and shows that designed proteins can be rapidly generated to interfere with the function of individual members of redundant plant protein families. Expressed from tissue-specific or inducible promoters, these binders can resolve where and when a given target protein acts, a question that constitutive loss-of-function alleles cannot address. We anticipate that this approach will be broadly applicable to the many plant gene families in which genetic redundancy has so far masked the functions of individual members. Dissecting the specific signaling function of SPX4 will be a priority for future studies of inositol pyrophosphate-mediated nutrient signaling.

## Materials and methods

### Plant material and growth conditions

*Arabidopsis thaliana* accession Columbia-0 (Col-0) was used as the wild-type control. Higher order spx mutants were based on the previously reported *spx1-1 spx2-1* mutant (*spx1-1,* SALK_092030C; *spx2-1*, SALK_080503C) T-DNA alleles (Puga et al., 2014). *SPX3* and *SPX4* loss-of-function alleles were CRISPR/Cas9-generated in Col-0 wild-type and *spx1-1 spx2-1* mutant backgrounds. Higher-order combinations were obtained through crossing. Allele identities were determined using genotyping PCR. Primer sequences and deletion boundaries are provided in Supplemental Table 5. Soil-grown phenotypes were obtained from *Arabidopsis thaliana* plants cultivated in Einheitserde Classic potting substrate (CL Ton Kokos mix, containing white peat moss, coconut fiber, and clay). Plants were maintained in controlled growth chambers at 22°C and 50% relative humidity under long-day conditions (16 h light/8 h dark), with a photosynthetic photon flux density of approximately 120 µmol m⁻² s⁻¹. Rosette and shoot phenotypes were recorded with a Canon EOS250D camera (Canon, Japan) at 4 or 6 weeks after germination, as indicated in the corresponding figure legends. For seedling experiments, seeds were surface sterilized using 70% (v/v) ethanol, stratified at 4°C for 2 days, and germinated on half-strength Murashige and Skoog (^1/2^MS, Duchefa) media plates containing 1% (w/v) sucrose and 0.8% (w/v) agar. After 8 days, seedlings were transferred to phosphate-deficient ^1/2^MS medium supplemented with 0, 1, or 10 mM inorganic phosphate (Pi) and grown for additional 6 days. Pi was supplied as a KH₂PO₄/K₂HPO₄ mixture (pH 5.7). Plates were transferred to a controlled-environment growth chamber (Percival SE-41AR3; CLF PlantClimatics) maintained at 70% relative humidity under long-day conditions (16 h light at 22°C and 250 µmol m⁻² s⁻¹, followed by 8 h darkness at 18°C). Representative seedlings were captured at the end of the treatment (14 d after germination) with a flat-bed scanner (Epson perfection V600 Photo, Epson). Wild type and CRISPR/Cas9-edited *Marchantia polymorpha* plants were derived from the male accession Takaragaike-1 (Tak-1). Plants were maintained and propagated asexually using gemmae or thallus fragments on half-strength Gamborg’s B5 medium (Sigma) supplemented with 0.8% (w/v) plant cell culture agar (Huberlab). The medium was adjusted to pH 5.5 using KOH and poured into 90-mm square Petri dishes (Greiner). Plants were cultivated at 22°C under continuous white LED illumination (60 µmol m⁻² s⁻¹). Flat and vertical thallus growth phenotypes were recorded respectively using an Epson Perfection V600 Photo scanner and a Canon EOS 250D camera.

### Generation of Arabidopsis genetic materials

Constructs were cloned by Gibson assembly (Gibson et al., 2009) or MultiSite Gateway recombination (Karimi et al., 2005). Cloning primers are listed in Supplemental Table 5. Binary constructs were introduced into *Agrobacterium tumefaciens* strain GV3101 and subsequently transformed into *Arabidopsis thaliana* plants using the floral-dip method (Clough and Bent, 1998). Briefly, Agrobacterium cultures were harvested and resuspended in infiltration solution containing 5% (w/v) sucrose and 0.05% (v/v) Silwet L-77 (Phytotech Labs, USA). Developing inflorescences were immersed in the suspension for several seconds, and the plants were maintained under high humidity overnight before being returned to standard growth conditions. T1 seeds were collected at maturity, and primary transformants were selected using the corresponding vector-specific resistance or seed-fluorescence markers. CRISPR/Cas9-directed gene editing of SPX3 and SPX4 was done using pEF004/pEF005 shuttle-in vectors and pBay-Bar-CRmCherry (Chen et al., 2025). Target-specific guides designed from CRISPR-PLANT2 (http://crispr.hzau.edu.cn/CRISPR2/) were introduced by mutagenesis PCR, and guide cassettes were inserted by XmaJI/MluI digestion sites and Gibson assembly. For PHR1, PAP1 and BZR1 CRISPR editing, the phosphinothricin-resistance and AT2S3:mCherry cassettes were replaced with proOLE1:FastRed cloned from pFR7m34GW, yielding pBay-EC1Cas9-CR-FR. Guides were introduced into pEF004/pEF005 by mutagenesis PCR and assembled into the EcoRI/HindIII-digested destination vector pBay-EC1Cas9-CR-FR by Gibson assembly. Mature T1 seeds were harvested and screened for transgenic individuals using the RFP seedcoat marker. The edited individual plants were identified by Sanger Sequencing and Cas9-free lines were obtained in T2 or T3 generations without seedcoat markers. The SPX1-GFP and SPX3-GFP reporter lines were previously generated (Zhu et al., 2019). The SPX1-GFP and SPX3-GFP lines were crossed to *spx1-1 spx2-1 spx3-cr1* plants for complementation assays. SPX2 reporter lines were generated by expressing the SPX2-mVenus fusion protein from the SPX2 promoter (*proSPX2*, 2,193-bp region upstream of Arabidopsis SPX2 start codon). The construct was assembled into pUC57-L4_EcoRV-XbaI-BamHI_R1 to generate L4-proSPX2-R1 by Gibson assembly. The genomic SPX2 sequence without stop codon was introduced into gateway entry vector pDONR207 by BP reaction (Thermo Fisher, USA), then combined with the promoter entry L4-proSPX2-R1 and C-terminal fusion entry R2-mVenus-L3 assembled into the destination vector pH7m34GW by LR reaction (Thermo Fisher, USA). The *proSPX2*::SPX2-mVenus was transformed into *spx1-1 spx2-1 spx3-cr1* and positive T1 transgenic lines were selected with 20 mg/L hygromycin on ^1/2^MS plates. The CCmu, IP8mu and MYBmu SPX2 variants were obtained as synthetic genes with attB1 and attB2 adapters (Twist Bioscience, provided in Supplemental Table 6). Fragments were introduced into pDONR207 via BP reaction and assembled with the SPX2 promoter and a C-terminal mVenus tag in pFR7m34GW via LR reaction (Thermo Fisher, USA). The variants carried the following point mutations: CCmu, H124A/Y138K/F170V/N176A/E183K/D187K (in coding sequence); IP8mu, Y25F/K29A/K33A/K143A/K146A/K147A/K150A (in genomic sequence); and MYBmu, E90A/K97A/E98A/D101A (in genomic sequence). The aforementioned variant constructs were introduced into the *spx1-1 spx2-1 spx3-cr1* mutant and positive T1 transgenic lines were selected with the FastRed seedcoat marker. Molecular binders were stably expressed in Arabidopsis by obtaining a synthetic gene lacking a stop-codon for AtSPX2 binder1 (Twist Bioscience, Supplemental Table 6) and cloned into pDONR207 via BP reaction (Thermo Fisher, USA). Then *proUBQ10*-pDONR P4P1R, SPX2 binder1-pDONR207 and 6xHA-pDONR P2R P3 were assembled together into pFR7m34GW by LR reaction (Thermo Fisher, USA) to express SPX2 binder1 with a C-terminal 6×HA tag. Positive transformants were screened with the FastRed seedcoat marker.

### Generation of Marchantia transgenic lines

MpSPX (Mp1g27550, https://marchantia.info) was targeted with the CRISPR/Cas9 system (Sugano et al., 2018). Three guides were selected from Casfinder (https://marchantia.info/tools/casfinder/) and introduced into pMpGE_En03 entry vector using primers listed in Supplemental Table 5. The destination vector pMpGE010 was incubated together with the individual pMpGE_En03 vectors containing guide1/2/3 via Gateway LR reaction to obtain the final assembled constructs. The resulting plasmids were transformed into *Agrobacterium tumefaciens* GV2260 and used in sporeling transformation (Ishizaki et al., 2008). 7-day-old sporelings grown on solid ^1/2^Gamborg’s B5 medium were transferred to 4 mL liquid Gamborg’s B5 medium containing 0.1% N-Z amino A, 0.03% L-glutamine, 2% sucrose and 100 µM acetosyringone. After two days of co-culture (120 rpm horizontal shaker at 21 °C with continuous light at 150 µmol m−2 s−1), sporelings were washed with sterilized H_2_O and then transferred to Gamborg’s B5 media containing 100 µg/mL cefotaxime and 20 µg/mL hygromycin. To generate the over-expression constructs, the *MpSPX* coding sequence was amplified without stop codon from *Marchantia polymorpha* Tak-1 cDNA, introduced into pDONR207 by Gateway BP reaction and transferred by LR recombination to pMpGWB310, producing *proMpEF1α*::MpSPX-3×FLAG (Ishizaki et al., 2015). A *proMpEF1α*::MpSPX-tagRFP construct was assembled similarly into pMpGWB327. Sporeling transformation of *proMpEF1α*::MpSPX-3×FLAG and *proMpEF1α*::MpSPX-tagRFP was done in ^1/2^Gamborg’s B5 medium containing 0.5 μM chlorsulfuron. The artificial-miRNA fragment was synthesized by Twist Bioscience as an attB1 – miRNA1 – attB2 fragment, listed in Supplemental Table 6, introduced into pDONR207 and assembled with *proCaMV35S*-pDONR-P4 P1R in R4pMpGWB301 (Mano et al., 2018) via LR gateway reaction. The RNA interference lines were generated by regenerating thalli (Kubota et al., 2013) in the presence of 0.5 μM chlorsulfuron as selection marker.

### Segregation and seed abortion analysis

Siliques from the indicated genotypes were collected from flowering plants (∼6 weeks after germination) and opened to expose the developing seeds. Seeds were classified using a stereomicroscope (Leica S6D, Germany). The seed abortion rate was calculated as: seed abortion rate (%) = 100 × number of aborted seeds / total number of seeds examined. To analyze the segregation of the *spx2-1* allele, we genotyped 232 progeny of self-fertilized *spx134* plants that were heterozygous for *spx2-1* (*spx12+/-34*) by PCR (primers in Supplemental Table 5).

### Pi quantification

8-day-old seedlings from ^1/2^MS plates were transferred to ^1/2^MS plates supplemented with either 0, 1 or 10 mM Pi for another 6 days. 2-3 seedlings were pooled as one biological replicate and the whole seedling was blotted dry, weighed to determine fresh weight (FW), collected in a 1.5 mL Eppendorf tube containing 500 µL deionized H_2_O. Samples were frozen immediately in liquid N_2_ and thawed at 80 °C for 5-10 min. Next, samples were re-frozen at −80°C and subsequently incubated at 80°C for 1 h while shaking at 1,400 rpm. Following centrifugation, the inorganic phosphate (Pi) content in the supernatant was determined using a molybdate-based colorimetric assay (Ames, 1966). 20 µL of extract was mixed with 100 µL of reaction mixture containing ammonium molybdate, sulfuric acid, and sodium ascorbate. After incubation at 37°C for 1 h, absorbance was measured at 820 nm using a spectrophotometer (Tecan Infinite M Nano). Pi concentrations were calculated using a sodium phosphate standard curve and normalized to sample fresh weight (FW). Results are expressed as nmol Pi mg⁻¹ FW. Three biological replicates were analyzed per genotype and treatment. Pi levels in rosettes were determined by harvesting two rosette leaves per soil-grown plant of the indicated age, dry-blotted, finely chopped, and thoroughly mixed to ensure homogeneous sampling. Leaf fragments were randomly collected from the mixed material, weighed to determine FW, and transferred to 1.5 mL Eppendorf tubes containing 500 µL deionized H_2_O. Pi extraction and quantification were performed as described above. Four biological replicates were analyzed per genotype.

### Anthocyanin and pigment quantification

Arabidopsis seedlings and rosette leaves were sampled as described above for Pi quantification. Anthocyanins were extracted as previously described (Mehrtens et al., 2005). Approximately 10-30 mg of plant material was weighed, homogenized on ice, and extracted with 250 µL of acidic methanol (1% HCl, w/v). Samples were incubated overnight at 4°C and subsequently spun down at 14,000 rpm for 5 min at room temperature. The absorbance of the supernatants was measured at 530 and 657 nm using a spectrophotometer (Infinite M Nano, Tecan). The relative anthocyanin content was calculated as (A_530 nm_ − 0.25 × A_657 nm_)/FW (g) and expressed as corrected absorbance units per g fresh weight. Three to four biological replicates were analyzed per genotype and treatment.

Pigment levels in *Marchantia polymorpha* were quantified as previously described (Kondou et al., 2019). Approximately 50 mg of thallus tissue was frozen in liquid N_2_, homogenized using a tissue mill (MM400, Retsch) at 30 Hz for 15 s, and extracted with 500 µL of 80% methanol containing 1% HCl (v/v). Following overnight incubation at 4°C, samples were pelleted at 20,000 × g for 3 min at room temperature. The absorbance of the supernatants was measured at 310 nm using the same microplate reader and normalized to FW (g). Four biological replicates were analyzed per genotype and treatment.

### RNAseq assays

*Arabidopsis thaliana* seedlings of the indicated genotypes were grown for 8 days on ^1/2^MS medium and transferred to 0 or 1 mM Pi medium for 3 days before harvest. Three biological replicates were collected per genotype and condition. *Marchantia polymorpha* tissues were collected from 2-week-old plants grown on ^1/2^Gamborg’s B5 media. Three independent biological replicates were used in each sequencing group. Samples were homogenized using a Silamat S6 (Ivoclar Vivadent), and total RNA was extracted using the RNeasy Plant Mini Kit (Qiagen, cat. no. 74904). Library preparation and sequencing were performed by Novogene Europe. Poly(A) RNA was enriched, fragmented and reverse-transcribed, followed by second-strand synthesis, adapter ligation, library amplification and quality control. Libraries were sequenced on an Illumina platform to generate 150-bp paired-end reads. Raw read quality was assessed with FastQC v0.12.1 and aggregated with MultiQC (Ewels et al., 2016). Adapters and low-quality bases were removed with fastp v 0.22.0 (Chen et al., 2018), using the Illumina TruSeq adapter sequences, poly-G and poly-X tail trimming, base correction in the overlapping region of read pairs, a minimum base quality of 25 and a minimum retained read length of 36 nt. Trimmed reads were mapped to the *A. thaliana* TAIR10 reference assembly (Lamesch et al., 2012) annotated with Araport11 gene models (Cheng et al., 2017), or to the *M. polymorpha* Tak-1 v7.1 reference genome (Tanizawa et al., 2026) using STAR v2.7.10b (Dobin et al., 2013). Count tables were merged into single matrices in R v4.1.0. Differential expression was analyzed with DESeq2 (Love et al., 2014). The previously reported transcriptomic data for Mp*vip1^ge^*, Mp*pfa-dsp1^ge^* and Mp*nudt^ge^* (Laurent et al., 2024) were reanalyzed from raw sequencing reads (NCBI SRA BioProjects PRJNA1090032, PRJNA1088982, PRJNA1089142 and PRJNA1090651), using the same data processing and analysis pipeline. Raw sequencing reads have been deposited in the NCBI Sequence Read Archive (*A. thaliana*, <u>PRJNA1566101</u>, *M. polymorpha*, <u>PRJNA1566065</u>)

### Protein extraction and immunoblotting

Plant tissue was homogenized in the protein extraction buffer containing 50 mM Tris-HCl (pH 7.5), 150 mM NaCl, 1 mM EDTA and 1% (v/v) Triton X-100, supplemented with 1× cOmplete EDTA-free protease inhibitor cocktail (11873580001; Roche). Following protein solubilization on ice for 30 min, cell debris was removed by two consecutive centrifugation steps at 14,000 × g for 15 min at 4 °C. The clarified supernatants were collected and used directly for immunoblotting without affinity purification. Samples were heated at 95 °C for 5 min and equal amounts of protein were loaded on the home-made 10% Bis-Tris gels. Proteins were then transferred to a 0.2 µm PVDF membrane (IB34002; Thermo Fisher Scientific) with a semi-dry transfer system (iBlot 3; Thermo Fisher Scientific). Membranes were blocked for 1 h at room temperature in 5% (w/v) non-fat milk prepared in TBST (50 mM Tris-HCl, pH 7.5, 150 mM NaCl and 0.1% [v/v] Tween-20). Membranes were subsequently incubated overnight at 4 °C with HRP-conjugated primary antibodies diluted 1:5,000 in 5% (w/v) non-fat milk in TBST. GFP- and mVenus-tagged Arabidopsis SPX proteins were detected using anti-GFP-HRP antibody (130-091-833; Miltenyi Biotec). MpSPX-3×FLAG and SPX2-binder1-6×HA fusion proteins were detected using monoclonal anti-FLAG M2-HRP antibody (A8592; Sigma-Aldrich) and monoclonal anti-HA-HRP antibody (clone GG8-1F3.3.1; 130-091-972; Miltenyi Biotec), respectively. Chemiluminescent signals were developed using SuperSignal West Pico PLUS Chemiluminescent Substrate (34577; Thermo Fisher Scientific) and recorded using an Amersham Imager 680 (GE Healthcare). Total protein was visualized using ReadyBlue Protein Gel Stain (RSB-1L; Sigma-Aldrich) as a loading control.

### Affinity purification-mass spectrometry (AP-MS)

Two-week-old Tak-1 and Marchantia *proMpEF1α*::MpSPX #18 plants were harvested for AP-MS analysis. Around 1 g fresh weight tissue was collected for each biological replicate and 4 replicates were applied for each genotype. Then the samples were homogenized in the ice-cold AP–MS extraction buffer containing 50 mM Tris-HCl (pH 7.5), 150 mM NaCl, 1 mM EDTA and 1% (v/v) Triton X-100, freshly supplemented with 1x cOmplete EDTA-free protease inhibitor cocktail and 1x PhosSTOP phosphatase inhibitor cocktail (4906845001; Roche). Homogenates were solubilized on ice for 30 min and clarified by two consecutive centrifugation steps at 14,000 × g for 15 min at 4 °C. The clarified extracts were incubated with pre-equilibrated anti-FLAG M2 magnetic beads (M8823; Sigma-Aldrich) 35 μL at 4 °C for 3 h under gentle rotation. Beads were recovered using a magnetic separator, and the unbound fraction was removed. The beads were washed four times with 1 mL wash buffer (50mM Tris-HCl pH 7.5, 150 mM NaCl, 1mM EDTA, 0.1% Triton X-100) and two times with 1 mL 2nd wash buffer (50mM Tris-HCl pH 7.5, 150 mM NaCl). Enriched proteins were submitted to an on-bead digestion using trypsin. In brief, dry beads were re-dissolved in 25 µL digestion buffer 1 (50 mM Tris, pH 7.5, 2M urea, 1 mM DTT, 5 ng/µL trypsin) and incubated for 30 min at 30 °C in a Thermomixer with 400 rpm. Next, beads were pelleted and the supernatant was transferred to a fresh tube. Digestion buffer 2 (50 mM Tris, pH 7.5, 2M urea, 5 mM CAA) was added to the beads, after mixing the beads were pelleted, the supernatant was collected and combined with the previous one. The combined supernatants were then incubated over night at 32 °C in a Thermomixer with 400 rpm; samples were protected from light during incubation. The digestion was stopped by adding 1 µL TFA and desalted with C18 Empore disk membranes according to the StageTip protocol (Rappsilber et al, Anal. Chem. 2003, 75, 663.). Dried peptides were re-dissolved in 2% ACN, 0.1% TFA (10 µL) for analysis. Samples were analyzed using an EASY-nLC 1200 (Thermo Fisher) coupled to a Q Exactive Plus mass spectrometer (Thermo Fisher). Peptides were separated on 16 cm frit-less silica emitters (MSWil, 75 µm inner diameter), packed in-house with reversed-phase ReproSil-Pur C18 AQ 1.9 µm resin (Dr. Maisch). Peptides were loaded on the column and eluted for 115 min using a segmented linear gradient of 5% to 95% solvent B (0 min: 5%B; 0-5 min -> 5%B; 5-65 min -> 20%B; 65-90 min ->35%B; 90-100 min -> 55%B; 100-105 min ->95%B, 105-115 min ->95%B) (solvent A 0% ACN, 0.1% FA; solvent B 80% ACN, 0.1%FA) at a flow rate of 300 nL/min. Mass spectra were acquired in data-independent acquisition (DIA) mode. A full scan was performed for mass range of 300–1650 m/z at a resolution of 70,000 FWHM and a normalized AGC target of 3×10^6^. Inject time was set to 60 ms. The full scan was followed by 30 variable window DIA scans from 300-1650 m/z, windows overlapped by 0.5 m/z. HCD fragmentation was performed at stepped normalized collision energies of 25, 27.5 and 30. MS/MS spectra were acquired with normalized AGC target of 3×10^6^ at a resolution of 35,000 FWHM, at an automated injection time. Raw data were analyzed with Spectronaut (version: 20.3.251215.92449) using DIA+ mode (library-free). Samples were searched against a database from *M. polymorpha* (MpTak_v7.1.protein) (Tanizawa et al., 2026), trypsin/P specificity was required, otherwise the default settings (BGS factory Settings) were used. The output of the Spectronaut search were exported as a customized Pivot Report containing LFQ and iBAQ intensities. Statistical analysis of the MaxLFQ values was carried out using Perseus (version 1.5.8.5, http://www.maxquant.org/). Quantified proteins were log2 transformed. After grouping samples by condition only those proteins were retained for the subsequent analysis that had three valid values in one of the conditions. Two-sample Student’s t-tests were performed using a permutation-based FDR of 5%. Alternatively, quantified proteins were grouped by condition and only those hits were retained that had 4 valid values in one of the conditions. Missing values were imputed from a normal distribution (1.8 downshift, separately for each column). Volcano plots were generated in Perseus using an FDR of 5% and an S0=1. The Perseus output was exported and further processed using Excel and provided in Supplemental Table 3. For data visualization, quantitative AP–MS data from FLAG-tagged *proMpEF1α*::MpSPX#18 and Tak-1 control samples (four biological replicates per group) were analyzed at the protein-group level. Log₂ fold changes were calculated from differences in mean log₂-transformed protein intensities between the two groups. Statistical significance was assessed using two-sided, unpaired Student’s t-tests assuming equal variances.

### Confocal imaging

The *proSPX1*::SPX1-GFP / *spx1-1* and *proSPX3*::SPX3-GFP / Col-0 reporter lines have been previously reported (Zhu et al., 2019), the *proSPX2*::SPX2-mVenus reporter and *proSPX4*::SPX4-GFP / Col-0 were generated for this study. Seedlings were grown on standard ^1/2^MS medium for 8 days before being transferred to treatment plates containing 1 mM or 0 mM Pi for an additional 4 days. Roots and cotyledons were imaged with propidium iodide counterstaining. Roots and cotyledons were stained with 10 µg/mL propidium iodide for 5-10 min, rinsed three times with H_2_O and mounted in 5% (v/v) glycerol solution for imaging. GFP/mVenus fluorescence was excited using a 488 nm argon laser at 30% transmission and detected between 489 and 551 nm. Propidium iodide (PI) fluorescence was excited using a 543 nm HeNe laser at 15% transmission and detected between 591 and 679 nm.

The Marchantia *proMpEF1α*::MpSPX-tagRFP reporter was imaged in gemmae and thalli from 3-week-old plants grown on ^1/2^Gamborg’s B5 medium. TagRFP fluorescence was excited using a 543 nm HeNe laser at 30% transmission, and emission was collected between 569 and 631 nm. Confocal imaging was conducted using a Zeiss LSM 780 NLO microscope at the Photonic Bioimaging Center, University of Geneva, Switzerland. Images were processed and analyzed using ZEN 2.0 (Blue Edition, Zeiss) and Fiji (ImageJ) (Schindelin et al., 2012).

### PP-InsP quantification by CE-ESI-MS

Inositol phosphates (InsPs) and inositol pyrophosphates (PP-InsPs) were extracted and quantified using titanium dioxide (TiO₂) enrichment followed by capillary electrophoresis-electrospray ionization mass spectrometry (CE-ESI-MS), based on previously described procedures (Laurent et al., 2024), with modifications. Three-week-old Arabidopsis seedlings grown on ^1/2^MS plates with 1% sucrose were harvested, and 200 mg of pooled seedlings was collected with four biological replicates analyzed per genotype. For each sample, 5 mg of TiO₂ beads (Titansphere, 5 µm; GL Sciences) was washed with 1 mL of distilled H_2_O and centrifuged at 3,500 × g for 1 min at 4°C. The beads were subsequently washed with 1 mL of 1 M perchloric acid and resuspended in 50 µL of 1 M perchloric acid. Plant material was flash-frozen in liquid N_2_, homogenized using 2 mm glass beads, and immediately extracted with 1 mL of ice-cold 1 M perchloric acid. After rotation for 10 min at 4°C, samples were centrifuged at 16,000 × g for 15 min at 4°C. The supernatants were transferred to tubes containing the prewashed TiO₂ beads, vortexed, and rotated for 15 min at 4°C. The beads were collected by centrifugation at 5,000 × g for 1 min at 4°C and washed twice with 500 µL of ice-cold 1 M perchloric acid, followed by centrifugation at 3,500 × g for 1 min at 4°C. Bound InsPs and PP-InsPs were eluted twice with 200 µL of approximately 2.8% (v/v) ammonium hydroxide by vortexing, rotating for 5 min, and centrifuging at 3,500 × g for 1 min. The two eluates were combined and centrifuged at 16,000 × g for 2 min at 4°C. The resulting supernatants were transferred to fresh tubes and immediately dried under vacuum using a SpeedVac concentrator (Eppendorf, Germany) at 30°C. Dried extracts were stored at -20°C until reconstitution and quantification by CE-ESI-MS. The CE-ESI-MS was done as described previously (Qiu et al., 2020; Laurent et al., 2024), with slight modifications. InsP/PP-InsP quantification was performed using an Agilent CE-QQQ system comprising an Agilent 7100 CE, an Agilent 6495C Triple Quadrupole mass spectrometer, and an Agilent Jet Stream electrospray ionization source, coupled via an Agilent CE-ESI-MS interface. The sheath liquid, consisting of a 50:50 (v/v) mixture of isopropanol and H₂O, was delivered at a constant flow rate of 10 μL/min using an isocratic Agilent 1200 LC pump equipped with a splitter. Separation was performed in a fused-silica capillary (100 cm total length, 50 μm i.d., and 365 μm o.d.). The background electrolyte (BGE) consisted of 35 mM ammonium acetate, adjusted to pH 9.75 with ammonium hydroxide. Before each sample run, the capillary was flushed with BGE for 400 s. Samples were injected at 100 mbar for 15 s (approximately 30 nL). The separation was performed at 30 kV, with a CE current of 20 μA. The MS source parameters were as follows: gas temperature, 150 °C; gas flow rate, 11 L/min; nebulizer pressure, 8 psi; sheath gas temperature, 175 °C; capillary voltage, −2000 V; and nozzle voltage, 2000 V. The negative high-pressure and low-pressure RF voltages were set to 70 and 40 V, respectively. Multiple reaction monitoring (MRM) parameters for InsPs were used as previously reported. For sample preparation, 40 μL of ultrapure water was added to each dried sample to reconstitute the InsP/PP-InsP. The samples were vortexed and sonicated for 5 min, followed by centrifugation. 5 μL aliquot of the supernatant was collected for subsequent analysis. 5 μL internal standards (IS) were spiked into the samples using a stock solution containing 8 μM [¹³C₆]2-OH InsP₅, 40 μM [¹³C₆]InsP₆, 2 μM [¹³C₆]1-InsP₇, 2 μM [¹³C₆]5-InsP₇, and 2 μM [¹³C₆]1,5-InsP₈ (Harmel et al., 2019). These internal standards were used for isomer assignment and quantification of InsPs and PP-InsPs (Qiu et al., 2020; Haas et al., 2022; Qiu et al., 2023). Quantification of 1,5-InsP₈, 5-InsP₇, 1-InsP₇, InsP₆ and 2-OH InsP₅ was performed by spiking known amounts of the corresponding heavy-isotope-labelled reference standards into the samples.

### Split-luciferase assays

Split-luciferase assays in *Nicotiana benthamiana* were performed as previously described (Zhou et al., 2018; Wang et al., 2021) with modifications. Coding sequences of the designed binders targeting AtSPX2 and MpSPX, together with the *Marchantia polymorpha* PHR homolog MpPHR1 (MpGARP5; Mp7g11330), were synthesized with stop codons as attB1-insert-attB2 fragments (Twist Bioscience) and introduced into pDONR207 using Gateway BP recombination. All binder sequences contain a single FLAG tag at the C-terminal before the stop codon. The synthesized sequences were shown in Supplemental Table 6. The resulting entry clones, together with the existing AtSPX2-pDONR207, MpSPX-pDONR207 and AtPHR1-pDONR207 (Zhu et al., 2019), were transferred into the appropriate pGWB-nLUC or pGWB-cLUC destination vectors by Gateway LR recombination (Wang et al., 2021). MpPHR1 and AtPHR1 were used as reference interaction partners, whereas the pCAMBIA1300-cLUC empty vector served as a negative control (Zhou et al., 2018). The resulting constructs were introduced into *Agrobacterium tumefaciens* strain GV3101, and positive transformants were cultured for 16 h at 30°C. Bacterial cells were resuspended in infiltration buffer containing 10 mM MES (pH 5.7), 10 mM MgCl₂ and 150 µM acetosyringone, adjusted to an OD₆₀₀ of 1.0, and infiltrated into the abaxial surface of leaves from four-week-old *Nicotiana benthamiana* plants. After 48 h of incubation in a growth chamber with the same settings as Arabidopsis, 1 mM D-luciferin potassium salt (Invitrogen) was applied, and luminescence signals were recorded using a NightShade imaging system (LB985; Berthold Technologies). Luminescence intensity was expressed as counts per second (cps) and visualized using a pseudocolor scale.

### Visualization of gene expression in the Arabidopsis seed atlas

Expression patterns of SPX, PHR/PHL and VIH genes were examined using the *A. thaliana* seed single-nucleus RNA-sequencing explorer (https://seedatlas.wi.mit.edu/, GEO accession GSE295007) (Martin et al., 2026). The ATLAS dataset was selected, with “Level 1 timed” annotations to distinguish major tissue types at 3, 5 and 7 days after pollination. Genes were queried using their Arabidopsis Genome Initiative identifiers and visualized together using the “Dotplot” option. Dot size indicates the percentage of nuclei with detected expression, and color indicates normalized expression as displayed by the website.

### Binder design

Binders against the MpSPX (Mp1g27550, https://marchantia.info) and AtSPX2 (At2g26660, https://arabidopsis.org) were designed using the BindCraft default_4stage_multimer approach with the relaxed_filters setting (Pacesa et al., 2025). This design and filtering workflow yielded a total of 100 accepted binder designs for each receptor. Putative SPX – binder complexes were validated by AlphaFold3 (Abramson et al., 2024) and by manual inspection in Coot (Emsley and Cowtan, 2004). Selection of top binders to be validated in split-luciferase assays in *N. benthamiana* was made based on the BindCraft scoring metrics such as pLDDT, iPTM and iPAE and by choosing structurally diverse binder candidates.

### Protein expression and purification

Full length MpSPX was amplified from *M. polymorpha* complementary DNA (ecotype Tak-1) and cloned in vector pET-HSsumo providing Ulp1 (Ubiquitin-like-specific protease 1) N-terminal cleavable StrepII and 10×His affinity tags and SUMO (Small Ubiquitin-like Modifier) solubility tag. Full length AtSPX2 was amplified from *A. thaliana* complementary DNA (ecotype Col-0) and cloned in vector pMH-HT providing tobacco etch virus (TEV) protease cleavable N-terminal 7×His affinity tag. The coding sequences for MpSPX binder1, AtSPX2 binder1 and AtSPX2 binder1 mut ^4x^ (Y37A, R38E, Y69A, M80A), codon optimized for expression in *E. coli,* were synthesized by Twist Bioscience and cloned in a pET vector providing tobacco etch virus (TEV) protease cleavable C-terminal Twin-StrepII and 9×His affinity tags. MpSPX and AtSPX2 were expressed in *E. coli* Rosetta2 (DE3) cells, MpSPX binder1 and AtSPX2 binder1 in *E. coli* BL21 (DE3). For recombinant protein expression, cells were grown at 37°C in terrific broth (TB) medium to an OD_600nm_ of ∼0.6. After reducing the temperature to 18°C, protein expression was induced with 0.3 mM isopropyl β-D-galactoside (IPTG) for 16 h. Cells were centrifuged at 2,500 × g and 4 °C for 20 min, resuspended in lysis buffer (50 mM Bis-Tris pH 7.5, 300 mM NaCl, 0.5 mM TCEP, 0.05 mM EDTA) supplemented with EDTA-free protease inhibitor cocktail (Roche) and DNaseI (∼10 µg/ml) (Roche), snap-frozen in liquid N_2_, and stored at -80°C. For protein preparation, cells were thawed, supplemented with lysozyme (∼500 µg/mL), and disrupted using a sonicator. Cell lysates were centrifuged at 50,000 × g and 4°C for 1 h and filtrated using 0.45 μm filters (Durapore Merck). MpSPX, MpSPX binder1, AtSPX2 binder1 and AtSPX2 binder1 mut^4x^ lysates were loaded onto an Ni^2+^ metal affinity column (HisTrap Excel 5 ml, Cytiva) equilibrated in buffer A (50 mM KPi pH 7.8, 500 mM NaCl). The column was washed with 25 ml of buffer A and subsequently eluted onto a Strep-Tactin XT 4flow 5 ml column (IBA) in buffer A supplemented with 250 mM imidazole (pH 7.8). The Strep-Tactin affinity column was further washed with 25 ml buffer (25 mM Tris pH 7.5, 250 mM NaCl and 0.5 mM EDTA), and the protein was eluted from the Strep-Tactin column with buffer C (10 mM Tris pH 8.0, 150 mM NaCl, 1 mM EDTA, 50 mM biotin, 1xBTX, IBA). AtSPX2 lysate was loaded onto a 5 mL HisTrap HP Ni^2+^ affinity column (GE Healthcare) equilibrated in buffer A. The column was washed with 25 ml of buffer A and subsequently the protein was eluted in a gradient from 0 to 500 mM imidazole in buffer A. The purified proteins were cleaved by TEV or Sumo protease overnight at 4°C (1:100 ratio) and, for AtSPX2 dialyzed against buffer D (20 mM HEPES pH 7, 200 mM NaCl, 0.2 mM TCEP). The tag-free protein was separated from the tag and from TEV or Sumo protease by a second Ni^2+^ affinity chromatography step. Finally, the untagged MpSPX was applied to a HiLoad 75 16/600 pg column (Cytiva) equilibrated in buffer E (25 mM HEPES pH 7.5, 250 mM NaCl). MpSPX binder1, AtSPX2 binder1 and AtSPX2 binder1 mut^4x^ were applied to Superdex 75 10/300 pg equilibrated in buffer E. AtSPX2 was applied to Superdex 200 10/300 equilibrated in buffer D. Fractions containing the purified protein were concentrated and stored at -80°C.

### Grating coupled interferometry

GCI experiments were performed using the Creoptix WAVE system (Malvern Panalytical). Binding of binders to MpSPX and AtSPX2 was measured using 4PCH WAVEchips. Borate buffer (100 mM sodium borate, pH 9.0, 1 M NaCl, Xantec) injections were used to condition the chips. MpSPX and AtSPX2 were immobilized using standard amine coupling. Chips were activated using a 1:1 mix of 400 mM N-(3-dimethylaminopropyl)-N′-ethylcarbodiimide hydrochloride and 100 mM N-hydroxysuccinimide (Xantec). Protein ligands (in 10 mM sodium acetate, pH 5.0) were injected to the desired chip surface at a concentration of 200 µg/ml. To minimize non-specific binding of analytes, a second injection of BSA (0.5% (w/v) in 10 mM sodium acetate, pH 5.0) was used to passivate the surface. Finally, the chip was then quenched by injecting 1 M ethanolamine. All kinetic analyses were performed at room temperature in running buffer (20 mM HEPES pH 7, 200 mM NaCl) supplemented with 0.1% (v/v) Tween and, when specified, 1 mM InsP_6_. Analyte concentrations were varied in 1:3 dilution series. All experiments were done in duplicates, blank injections were used for double referencing. Data analysis was performed with the Creoptix WAVEcontrol software (version 4.7.2), and data were fitted using one-to-one binding models. Plotting and data representation were performed using R (https://www.r-project.org, version 4.1.2).

## Data availability

RNAseq raw data have been deposited with the NCBI Sequence Read Archive (SRA) under Bioproject <u>PRJNA1566101</u> (*A. thaliana*) and <u>PRJNA1566065</u> (*M. polymorpha*). The mass spectrometry proteomics data have been deposited to the ProteomeXchange Consortium via the PRIDE partner repository (https://www.ebi.ac.uk/pride) with the dataset identifier PXD088125 and https://doi.org/10.6019/PXD088125. RNA seq reads are listed in Supplemental Tables 1 and 2, raw AP-MS data are shown in Supplemental Table 3 and the one-shot BindCraft binder designs are listed in Supplemental Table 4. Oligonucleotide sequences and synthetic DNA fragments are listed in Supplemental Tables 5 and 6.

## Acknowledgments

We thank A. Caregnato for help with the GCI assays, E. Levy for allowing us to perform the BindCraft calculations on his GPU server, and P. Raia and P. Rieu for their comments on the manuscript. This work was supported by Swiss National Science Foundation Sinergia grant CRSII5_209412 (to M.H.), by the HORIZON EUROPE European Research Council consolidator grant 818696 INSPIRE (to M.H.) and by the Deutsche Forschungsgemeinschaft (DFG) under Germany’s excellence strategy (CIBSS, EXC-2189, Project ID 390939984, to H.J.J.). Y.Z. is a Humboldt Postdoctoral Fellow by the Humboldt Foundation.

## Author contributions

H.C. and M.H. designed the project. H.C. performed plant genetics, physiology, in vivo biochemistry and cell biology experiments, E.C. expressed and purified SPX receptors and binders, and performed GCI binding assays. Y.Z. and H.C. quantified InsP/PP-InsP pools. F.R-R., L.B. and H.C. generated and analyzed transgenic *M. polymorpha* lines, H.C. and S.C.S. performed AP-MS analyses, J.Z. generated the *proSPX4*::SPX4-GFP reporter line, H.C. and M.H. performed RNAseq analyses, M.H. performed binder design, H.C., E.C., H.N., H.J.J. and M.H. analyzed data, H.C. and M.H. wrote the manuscript. All authors commented on the final document.

---

**Supplemental Figure 1.**
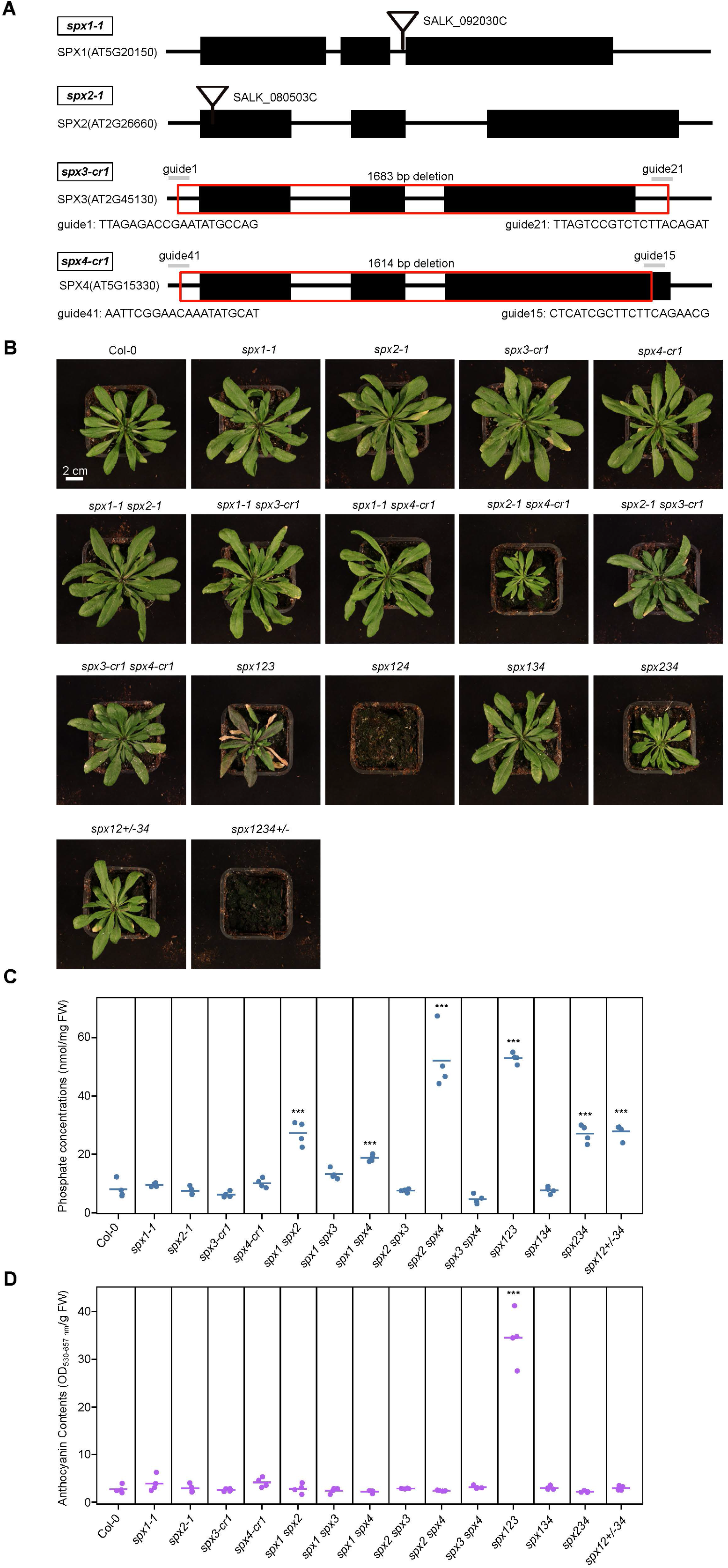
Generation and phenotypic characterization of higher-order *spx* mutants in *A. thaliana*. **(A)** Schematic representation of the *SPX1–SPX4* gene structures and mutant alleles used in this study. Black boxes indicate exons, connecting lines represent introns, and triangles mark T-DNA insertion sites. Red boxes indicate genomic regions deleted by CRISPR/Cas9-mediated genome editing. Insertion positions and deletion sizes are indicated. CRISPR/Cas9 mutants are indicated by -cr. **(B)** Representative rosette phenotypes of 6-week-old Col-0 wild type and the indicated single, double, triple, and higher-order *spx* mutant combinations grown under standard conditions in soil. Scale bar, 2 cm. **(C, D)** Quantification of total inorganic phosphate (Pi) content **(C)** and anthocyanin levels **(D)** in 6-week-old soil-grown plants. Each point represents one independent biological replicate (n=4 per group), and the horizontal bars indicate group means. Statistical significance was determined using a two-sided Dunnett’s multiple-comparison test, comparing each genotype with the wild-type control (Col-0) within the same treatment. P-values were adjusted using the single-step method (\**p* < 0.05, \*\**p* < 0.01, \*\*\**p* < 0.001).

**Supplemental Figure 2.**
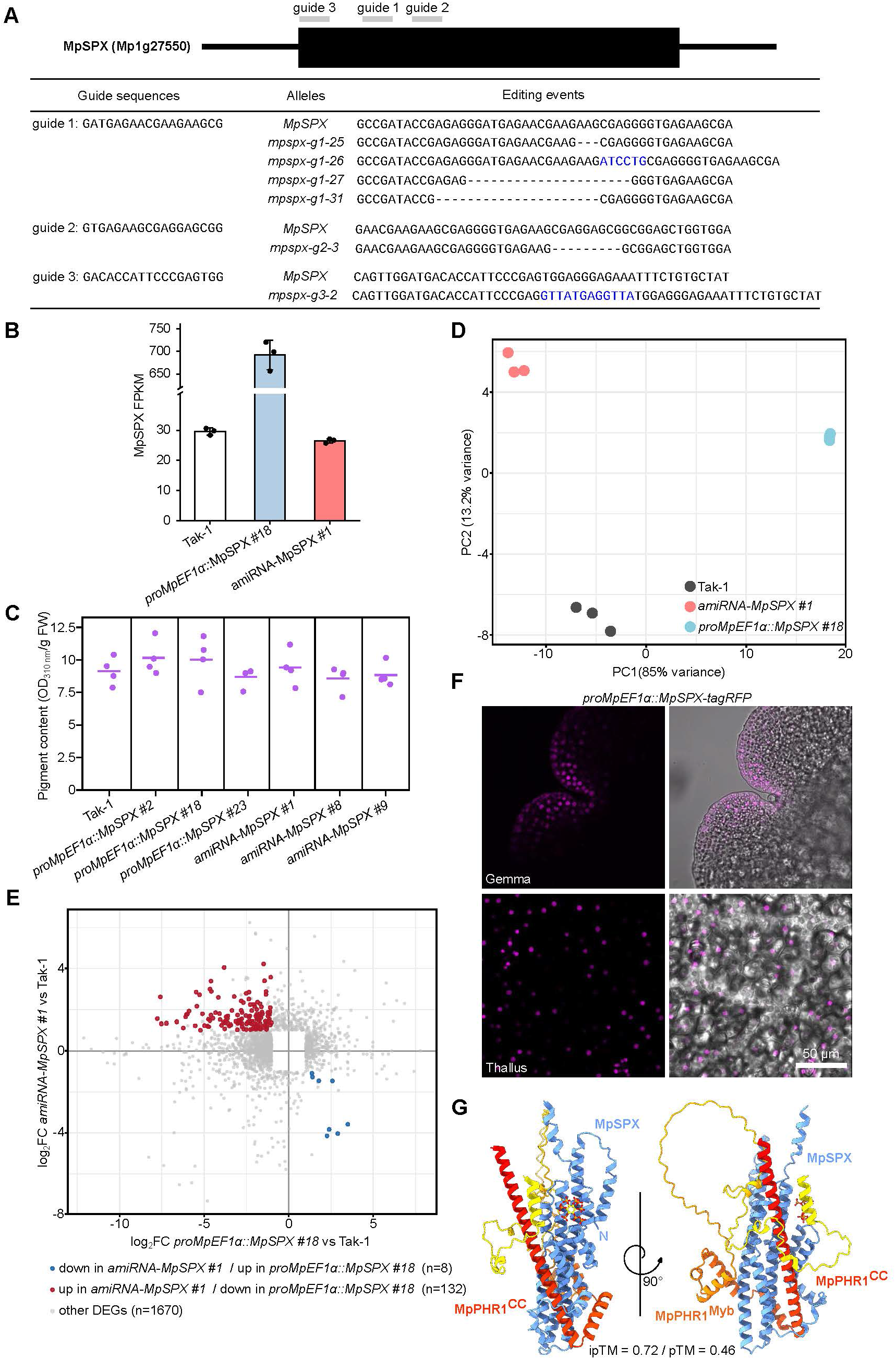
Generation and characterization of MpSPX CRISPR/Cas9-alleles, over-expression lines, and RNA interference knock-down mutants. **(A)** Schematic representation of the *MpSPX* (Mp1g27550, https://marchantia.info) gene and CRISPR/Cas9-mediated genome editing approach using three guide RNAs. Black boxes denote the coding region, the positions of guide RNA target sites are indicated (in gray). Guide RNA sequences and corresponding mutant alleles are shown below. Dashes indicate deleted nucleotides, and blue letters highlight sequence alterations relative to the wild type. **(B)** RNA-seq based MpSPX expression in Tak-1, *proMpEF1α*::MpSPX and amiRNA-MpSPX, expressed as fragments per kilobase per million mapped fragments (FPKM). Each dot represents an independent biological replicate (n=3). Bar indicates mean ± SD. **(C)** Quantification of pigment content in wild-type Tak-1, *MpSPX* over-expression (*proMpEF1α::*MpSPX-3xFLAG), and amiRNA-MpSPX lines. Three independent transgenic lines were analyzed for each construct. Each point represents one independent biological replicate (n=4 per group), horizontal lines indicate group means. Statistical significance was determined using a two-sided Dunnett’s multiple-comparison test, comparing each genotype with the wild-type control (Tak-1) within the same treatment (\**p* < 0.05, \*\**p* < 0.01, \*\*\**p* < 0.001). **(D)** Principal component analysis (PCA) of the Tak-1, amiRNA-MpSPX, and *proMpEF1α::*MpSPX RNA-seq experiment. Each dot represents an independent biological replicate (n=3 per genotype). **(E)** Comparison of transcript changes in *proMpEF1α::*MpSPX (x-axis) and amiRNA-MpSPX (y-axis), each relative to the Tak-1 wild type (log_2_ fold change, DESeq2). The plot shows all 1,810 genes significantly changed in at least one of the two lines (padj < 0.05, |log_2_FC| > 1). Genes that are significant in both lines in opposite directions are color-coded: red, induced in amiRNA-MpSPX and repressed in *proMpEF1α:*:MpSPX (n=132); blue, repressed in amiRNA-MpSPX and induced in *proMpEF1α::*MpSPX (n=8). All other differentially expressed genes are shown in grey. Values are from three biological replicates per genotype. Adjusted p-values are Benjamini–Hochberg-corrected Wald-test p-values (DESeq2). **(F)** Subcellular localization of MpSPX in transgenic *Marchantia polymorpha* plants expressing the *proMpEF1α::*MpSPX-tagRFP fusion protein. Representative fluorescence images of gemmae (upper panels) and thallus tissues (lower panels), merged fluorescence and bright-field images are shown alongside. Magenta indicates MpSPX-tagRFP fluorescence. Scale bars, 50 µm. **(G)** AlphaFold3 model of the MpSPX–MpPHR1 complex with an interface predicted template modeling (ipTM) score of 0.72, and a predicted template modeling (pTM) score of 0.46. Shown are ribbon diagrams with MpSPX in blue and MpPHR1 colored from N- to C-terminus from yellow to red. A modeled 1,5-InsP_8_ molecule is shown in bonds representation (CC, coiled-coil; Myb, Myb DNA binding domain).

**Supplemental Figure 3.**
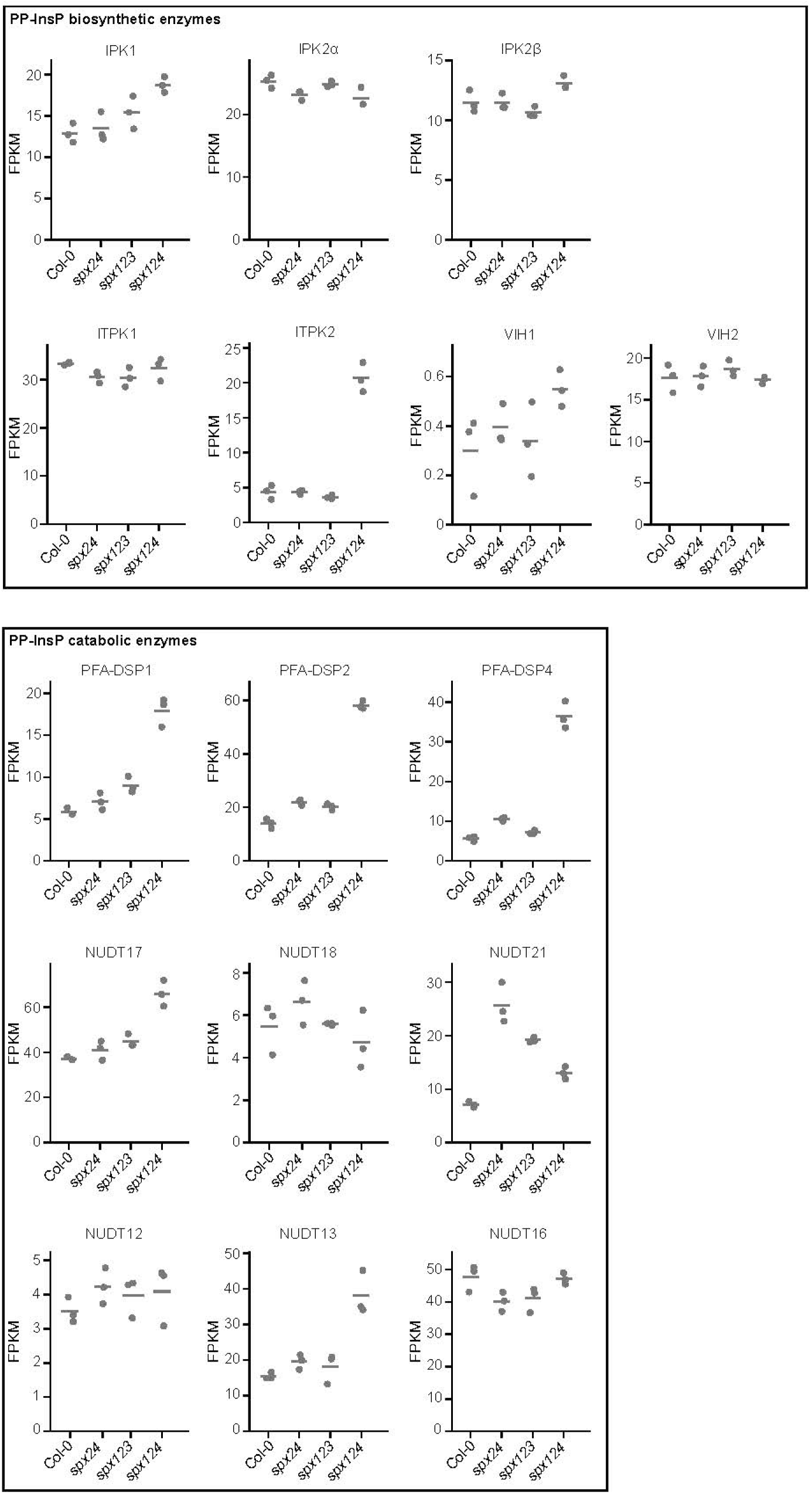
Expression profiles of PP-InsP biosynthetic enzymes in higher-order *spx* mutants. Expression of genes involved in PP-InsP synthesis or breakdown in Arabidopsis *spx* mutants. FPKM values derived from RNA-seq experiments are shown for 11-day-old Col-0, *spx123*, *spx24* and *spx124* seedlings grown in Pi-sufficient conditions. Each point represents one RNA-seq biological replicate (n=3 per genotype and Pi condition), the horizontal line represents the mean.

**Supplemental Figure 4.**
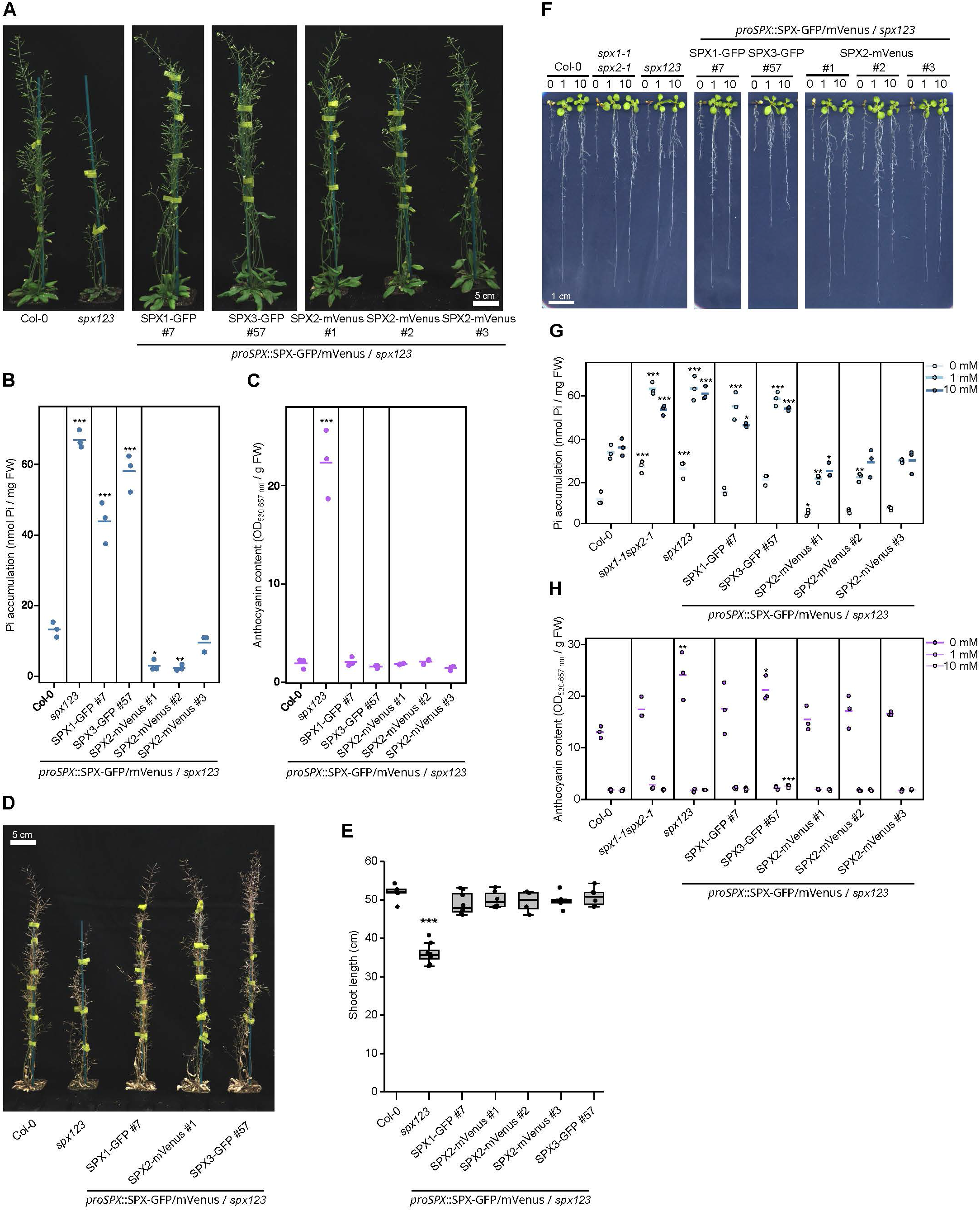
Phenotypic characterization of SPX - fluorescent protein fusion complementation lines. **(A)** Representative 5-week-old Col-0, *spx123*, and *spx123*-complementation lines. Scale bar, 5 cm. **(B)** Pi accumulation and **(C)** anthocyanin content in the indicated genotypes from (A) (n=3 biological replicates). The horizontal lines indicate the mean. Statistical significance was determined using a two-sided Dunnett’s multiple-comparison test, comparing each genotype with the wild-type control (Col-0) within the same treatment. **(D)** Adult phenotypes of the complementation lines from (A). Scale bar, 5 cm. (**E**) Shoot length quantification of adult plants. Shown are box plots, with boxes extending from the 25th to the 75th percentile and with the central line indicating the median. Whiskers extend to the most extreme data points within 1.5 times the interquartile range. Statistical significance was determined using two-sided Dunnett’s multiple-comparison test against Col-0. Asterisks indicate adjusted *p-*values (\**p* < 0.05, \*\**p* < 0.01, \*\*\**p* < 0.001). **(F)** Representative phenotypes of seedlings grown on ½MS medium for 8 days, followed by 6 days in the presence of either 0, 1, or 10 mM Pi. Scale bar, 1 cm. (**G**) Pi accumulation and (**H**) anthocyanin content of the seedlings shown in (F) (n=3 biological replicates per genotype and treatment). The horizontal lines indicate the mean. Statistical significance was determined using a two-sided Dunnett’s multiple-comparison test, comparing each genotype with the wild-type control (Col-0) within the same treatment. Asterisks indicate adjusted *p*-values (\**p* < 0.05, \*\**p* < 0.01, \*\*\**p* < 0.001).

**Supplemental Figure 5.**
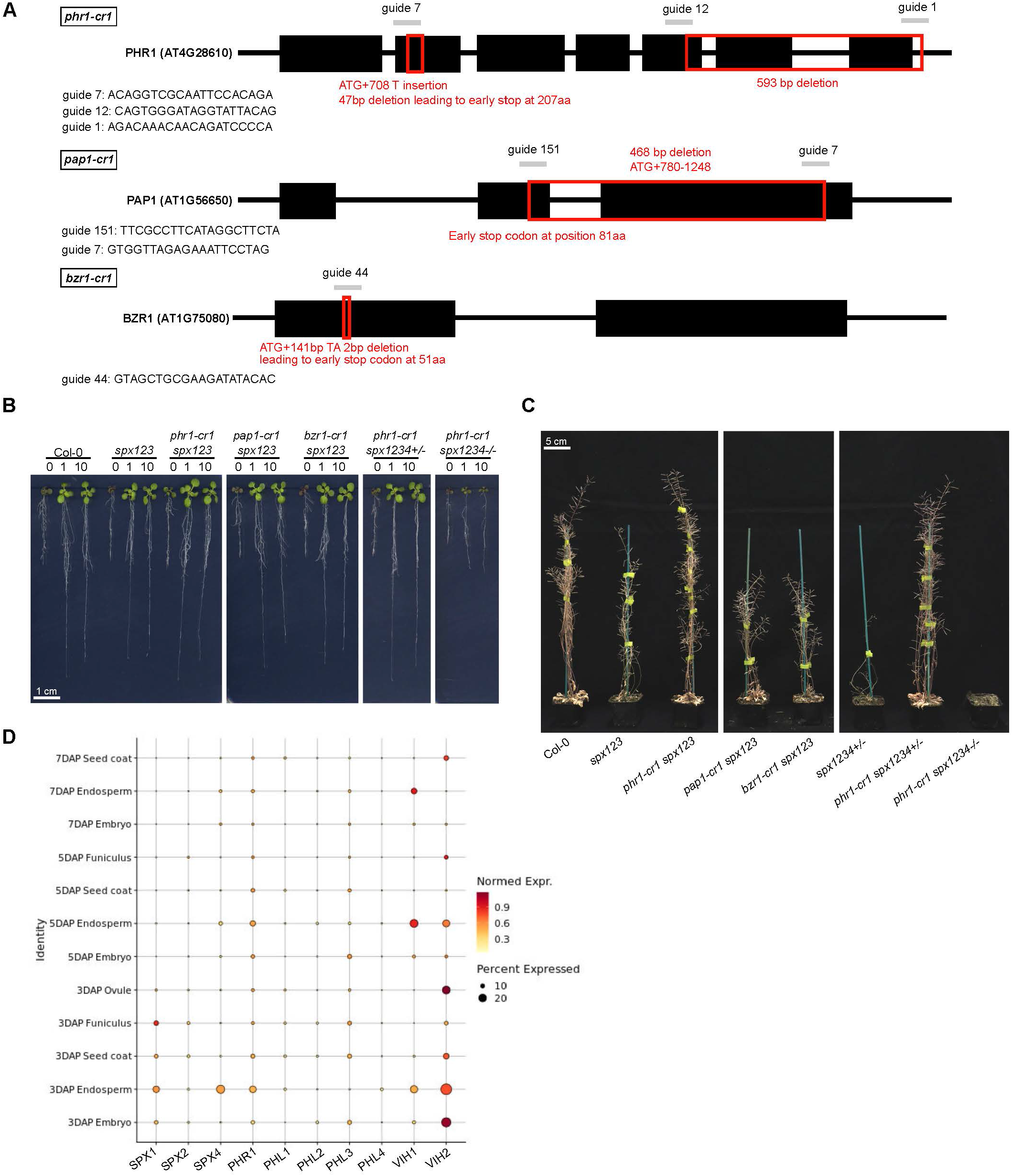
Genetic targeting of *PHR1*, *PAP1* and *BZR1* in higher-order *spx* mutants. **(A**) Schematic representation of CRISPR/Cas9-mediated genome editing of *PHR*1, *PAP*1, and *BZR*1. Black boxes represent exons, connecting lines indicate introns. Guide RNA target sites and sequences are indicated in gray. Red outlines highlight the edited genomic regions, with deletion sizes and predicted effects on coding sequences annotated for the corresponding mutant alleles. **(B**) Representative seedling images of the Col-0 wild type and the indicated higher-order *sp*x mutant combinations under different Pi conditions (0, 1, 10 mM Pi). Seedlings were grown for 8 days before being transferred to the indicated Pi conditions for an additional 6 days. Scale bar, 1 cm. **(C**) Representative images of fully senesced Col-0 plants and the indicated higher-order *sp*x mutant combinations, showing differences in final shoot length and plant stature. Scale bar, 5 cm. **(D**) Expression patterns of selected genes involved in Pi signaling and homeostasis across developing seed tissues at 3, 5, and 7 days after pollination (DAP). Dot size represents the percentage of cells expressing each gene, and color indicates normalized expression levels. Expression data were directly obtained from the *A. thaliana* seed single-cell RNA-seq explorer (https://seedatlas.wi.mit.edu/) (Martin et al., 2026).

**Supplemental Figure 6.**
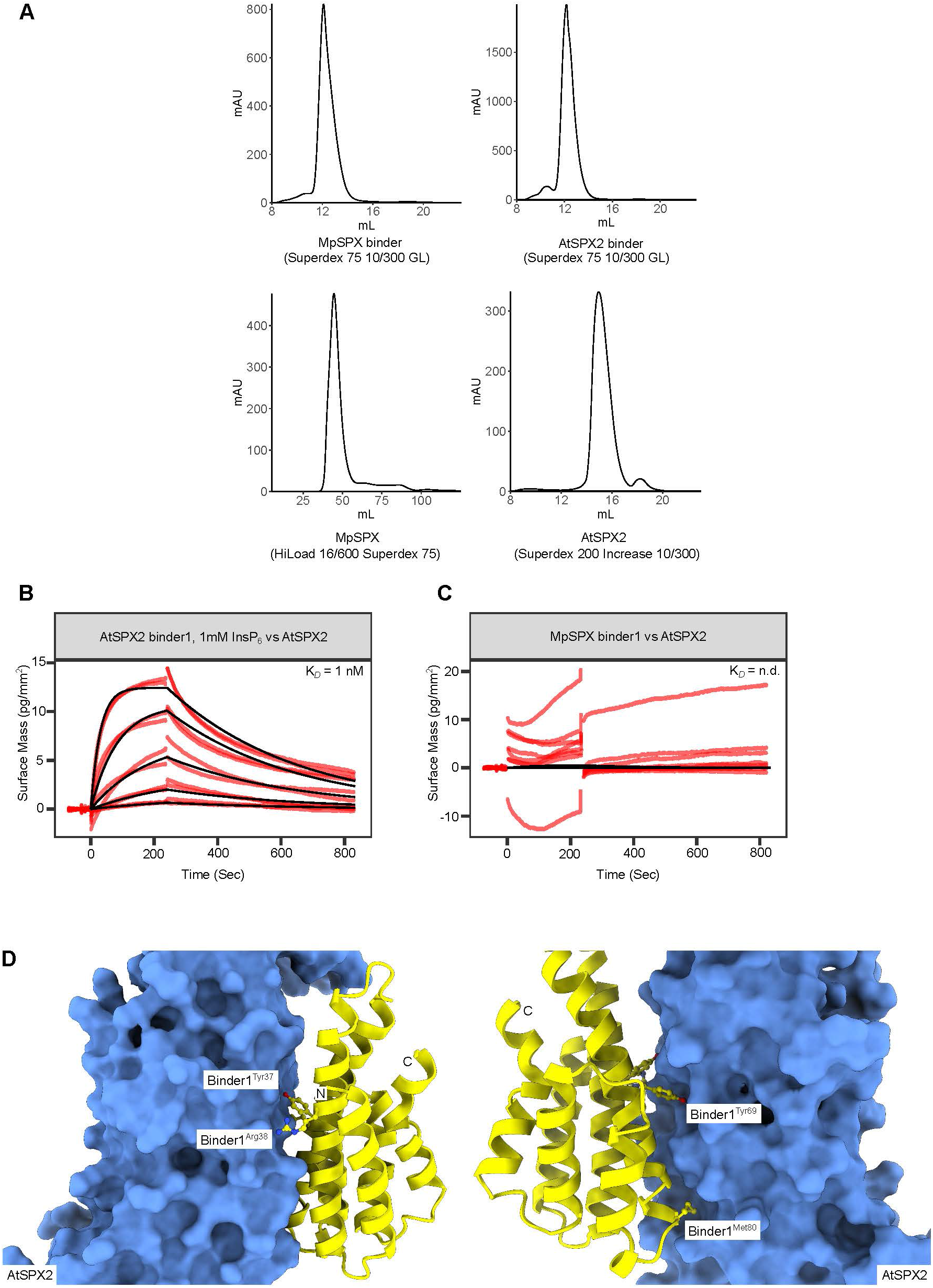
Biochemical characterization of SPX proteins and designed protein binders. **(A)** Size-exclusion chromatography (SEC) profiles of purified MpSPX binder1, AtSPX2 binder1, MpSPX, and AtSPX2. **(B)** Grating-coupled interferometry (GCI) analysis of AtSPX2 binder1 binding to AtSPX2 in the presence of 1 mM InsP_6_. Experimental sensorgrams (red) and the respective fits for a 1:1 binding model in black (n=2). Dissociation constants (K*_D_*) are reported alongside. **(C)** GCI analysis of MpSPX binder1 vs AtSPX2 (n.d., no binding detected). **(D)** Location of the AtSPX2 binder1 interface mutations. Shown is an AtSPX2 (molecular surface, in blue) – binder1 (yellow ribbon diagram) complex model with the interface residues in the AtSPX2 binder1 mut^4x^ mutant (Y37A/R38E/Y69A/M80A) highlighted in bonds representation.

**Supplemental Table 1. *A. thaliana* RNAseq analysis – read counts**

**Supplemental Table 2. *M. polymorpha* RNAseq analysis – read counts and comparisons**

**Supplemental Table 3. *M. polymorpha* AP-MS analysis**

**Supplemental Table 4. MpSPX / AtSPX2 binder sequences and design statistics**

**Supplemental Table 5. List of primers**

**Supplemental Table 6. List of synthetic DNA fragments**

